# Human and rodent cells have drastically different mitotic slippage kinetics and cell fates after chemotherapeutic antimitotic drug treatment

**DOI:** 10.64898/2026.12.20.775610

**Authors:** Beatriz Álvarez-Bernad, J. Fernando Díaz, María Á. Oliva, Duncan J. Clarke, Juan F. Giménez-Abián

## Abstract

Mitosis is the process by which a parent cell gives rise to two genetically identical daughters through the process of chromosome segregation. Due to the underlying premise that tumor cells proliferate rapidly and have reduced segregation fidelity, antimitotic drugs have become widespread in cancer therapy. Some antimitotics promote a transient mitotic block enforced by the Spindle Assembly Checkpoint, which becomes overridden (mitotic slippage) by poorly understood mechanisms. Paradoxically, these agents demonstrate clinical efficacy even in tumors with low proliferation rates. A further unresolved, yet clinically critical issue is that the efficacy of antimitotic drugs differs between cells in culture, preclinical rodent models and human patients. To determine the biological basis of this hinderance to the drug development pipeline, we performed the first in-depth quantitative analysis comparing the effects of three mechanistically distinct antimitotics. We determined the kinetics of mitotic slippage, rates of multinucleation, and micronuclei dynamics, comparing a diverse collection of commonly used human and rodent cell lines. Remarkably, with all treatments, rodent cell lines underwent mitotic slippage much faster than human cell lines, while human cells had dramatically increased frequencies of mitotic cell death. Furthermore, post-slippage survival and second-cycle completion rates were strikingly higher in the rodent cell lines. Because the rodent-versus-human interspecies differences held true across all three unrelated antimitotic chemotherapy agents, the data reveal a fundamental biological divergence in mammalian cell cycle control, making this divergence an essential consideration for future preclinical antimitotic screening. Furthermore, this may explain discrepancies between *in vitro*, *in vivo*, and preclinical studies.

## INTRODUCTION

Precise regulation of mitosis prevents the appearance of aneuploidies or chromosome instability (CIN) which can result in cancer and birth defects ^1,2^. One critical aspect is regulation of the cyclin B–Cdk1 complex ^3,4^, whose assembly promotes mitotic entry and whose disassembly promotes mitotic exit. The Spindle Assembly Checkpoint (SAC) maintains cyclin B–Cdk1 activity until successful biorientation of all chromosomes on the mitotic spindle.

In prometaphase, the microtubules of the bipolar spindle attach to the centromeres of the chromosomes via their kinetochores through a stochastic process^5–7^. Once a chromosome is bioriented at the metaphase plate (with each sister kinetochore attached to opposite poles of the spindle via the K-fibers), that chromosome is mechanically primed for segregation of its identical sister chromatids to opposite poles ^8^. In this scenario, other chromosomes that have not yet become bioriented could mis-segregate or become trapped in the cleavage furrow at cytokinesis, resulting in the generation of aneuploidies. To avoid aneuploidy, the SAC delays the onset of anaphase until the last chromosome biorients ^9^. Therefore, the SAC operates as a molecular surveillance mechanism, monitoring the attachment status of each kinetochore to the spindle and the tension between kinetochores of sister chromatids, and transduces these signals to cell cycle controls to prevent anaphase onset. At the molecular level, the SAC inhibits the degradation of cyclin B (which allows chromosome segregation and exit from mitosis, as well as providing directionality for the mitosis-to-G1 transition ^10^ and the opening of the cohesin ring (which allows the separation of sister chromatids) as well as the release of the final DNA catenations between sister chromatids ^11,12^. Together, these intricate mechanisms ensure that daughter cells receive one and only one copy of every chromosome, thereby reducing the risk of cancer initiation ^13–15^. Somewhat paradoxically, one of the most successful cancer treatments is the use of antimitotic drugs that target the mitotic spindle and the processes that ensure accurate chromosome biorientation^16,17^.

The widespread use of antimitotics in cancer therapy is based on the underlying principle that tumor cells have a dysregulated cell cycle and therefore grow and proliferate uncontrollably ^2^. In addition, cancer cells frequently have a reduced fidelity of chromosome segregation which sensitizes them to drugs targeting cell division. Antimitotics have various targets within mitosis: they can affect bipolar spindle assembly, as is the case for microtubule targeting agents (MTAs) ^18,19^; they can affect mitosis by inhibiting proteins involved in chromosome congression like CENP-E ^20,21^; or they can target the SAC machinery such as inhibitors of Aurora kinases, polo-like kinases, Mps1 kinase or Hec1 ^22^, or by directly inhibiting DNA unwinding and the separation of sister chromatids through the inhibition of topoisomerase II ^23^.

Cells treated with some of these antimitotic drugs inactivate the APC/C and remain arrested in mitosis (c-mitosis) ^24^ for a variable period of time ^13^. During this time, cells may undergo mitotic catastrophe ^25^ or evade the SAC, a process called mitotic slippage. Following evasion of the SAC (the molecular mechanism of which is currently a matter of controversy), cells may suffer different fates: cell death in interphase, G1 arrest, or initiation of a second cycle and round of mitosis ^26^. The threshold-competition network model explains how cells determine their fate following arrest in mitosis ^27^, either through the degradation of cyclin B (mitotic slippage) or through the activation of the caspase pathway (mitotic catastrophe/mitotic cell death). Cell survival following mitotic slippage depends on Bcl-xL expression levels ^28^ and there are significant differences in the timing and frequencies of cell death in interphase following mitotic slippage.

Mitotic slippage precludes correct segregation of the genetic material, resulting in cells with nuclear abnormalities including micronuclei and restitution nuclei ^29,30^. Because individual micronuclei have distinct chromosomal compositions (whether whole chromosomes or chromosome fragments) only some are capable of forming a nucleolus. Similarly, some micronuclei are unable to replicate or condense their chromosomes during mitosis ^31,32^. Occasionally, the appearance of these aberrant nuclear structures leads to defective and asynchronous replication of the DNA they contain, resulting in DNA damage and chromosome fragmentation, i.e. chromothripsis ^33^. Micronuclei also have a more fragile nuclear envelope prone to rupture and collapse due to defects in nuclear matrix components ^34^. One hypothesis is that micronucleation might explain the proliferation rate paradox ^35^ in cancer biology, the contradiction where antimitotic and cytotoxic drugs can effectively shrink solid tumors, even when the tumor cells have low rates of cellular proliferation.

The proliferation rate paradox applies to the antimitotic drug paclitaxel, a microtubule-stabilizing agent that is effective at killing tumor cells even with low proliferation rates ^35^. One explanation of this paradox is the bystander effect. Since antimitotics generate micronuclei, whose nuclear envelope tends to collapse, genetic material is exposed to the cytosol activating the cGAS-STING pathway. This triggers a signaling cascade leading to the synthesis of type 1 interferon, thereby activating the immune system ^36–39^ which in turn kills the initiator cell and the surrounding ones.

Rodents, primarily mice, are the standard mammalian model used in research ^40^ due to their biological and genetic similarity to humans, as well as their short life cycles and high reproduction rates ^41^. In pre-clinical studies, when a drug is tested in cell culture, it may yield excellent results; however, when transferred to an animal model, it may not prove as effective, and *vice versa* ^42^. This is a critical issue in the pipeline of drug development. Some studies comparing HeLa (human) and CHO (Chinese hamster) cells provided evidence that human cells might be more sensitive to microtubule targeting drugs than rodent cells ^43–48^, but in general this critical issue has been sparsely studied. Indeed, the limited understanding of the different responses of human and rodent cells to antimitotics is a major hurdle to current drug discovery pipelines.

To address this important knowledge gap, we painstakingly developed the necessary tools to quantitatively evaluate rodent versus human responses to antimitotics in a comprehensive and unified study. To provide sufficient temporal resolution and cytological detail over multiple cell cycles, it was necessary to develop cell lines that would allow live-cell time-lapse microscopy. For a comprehensive comparative analysis, we engineered a battery of human and different species of rodent cell lines (*Mus musculus*, *Rattus norvegicus* and *Cricetulus griseus*), including both transformed and non-transformed cells. Stable clones were isolated that express different labeled proteins to follow chromatin, mitotic spindles and nuclear envelope integrity during exposure to three antimitotic drugs: paclitaxel as a stabilizer ^17,49,50^ and maytansine as a destabilizer ^51–54^ both of which perturb tubulin dynamics, and GSK923295, a chromosome congression inhibitor ^20,55,56^. We compared the behaviour of the human and rodent cells lines, focusing on the kinetics of mitotic slippage and consequences including micronuclei dynamics and cell survival. To unequivocally distinguish between drug-specific effects and fundamental species-specific divergences in cellular response, we directly compared all three antimitotics.

The study revealed striking species-specific differences between human and rodent cells relevant to the drug discovery pipeline. Rodent cells induced mitotic slippage much faster than human cells and post-slippage second-cycle completion rates were strikingly higher. In stark contrast, human cells had drastically higher frequencies of mitotic cell death and interphase cell death after slippage compared to rodent cells, as well as an increased frequency of micronucleus formation. The data reveal a fundamental biological divergence in mammalian cell cycle control between human and rodent that must be incorporated as an essential consideration in future preclinical antimitotic screening strategies.

## RESULTS

### Human cells treated with antimitotics exhibit a strikingly elevated frequency of mitotic cell death and less mitotic slippage compared to rodent cells

The effects of the antimitotics paclitaxel, maytansine and GKS923295 on interphase and mitotic cells have been previously studied but not systematically comparing each agent ^57–59^. Therefore, we established the detailed cytologies of the cytoskeleton and nucleus by immuno-staining α-tubulin, pericentrin (PCNT), and NuMA (a full description of the phenotypes is provided in the Supplementary Material; Supplementary Figures: Fig S1A-S1E, Fig S2A-S2E, Fig S3A-S3E, Fig S4A-S4E, Fig S5A-S5E, Fig S6A-S6E). We then leveraged this detailed information to allow a quantitative analysis of the antimitotics effects in live imaging experiments, directly comparing human and rodent cells.

We monitored the cells over 48 hours by performing live-cell imaging experiments (Supplementary Figure S7, movie 1 and movie 2). Even under control conditions, the proliferating cell fraction did not reach 100% across the evaluated cell lines (only HeLa and NRK came close to this value), indicating that a subset of cells remains non-proliferative within the culture (Fig 1A, B). Treatment with the drugs did not induce major changes in the proliferating fraction for most cell lines tested and no significant species differences were observed. However, significant differences were observed in specific cell lines compared with the control (Fig 1A, B). We quantified the fate of each cell, classifying them according to the following criteria: Cells that: (1) did not proliferate, (2) died in interphase, (3) induced mitotic cell death, (4) remained arrested in c-mitosis, or (5) induced mitotic slippage (Fig 1C). Across all cell lines imaged, both control- and antimitotic-treated, relatively small percentages of cells either did not proliferate or died in interphase (Fig 1D, E, Supplementary Figure S8A, S8B), but the majority of cells entered mitosis then exhibited different behaviors following initial c-mitosis arrest.

**Figure 1.**
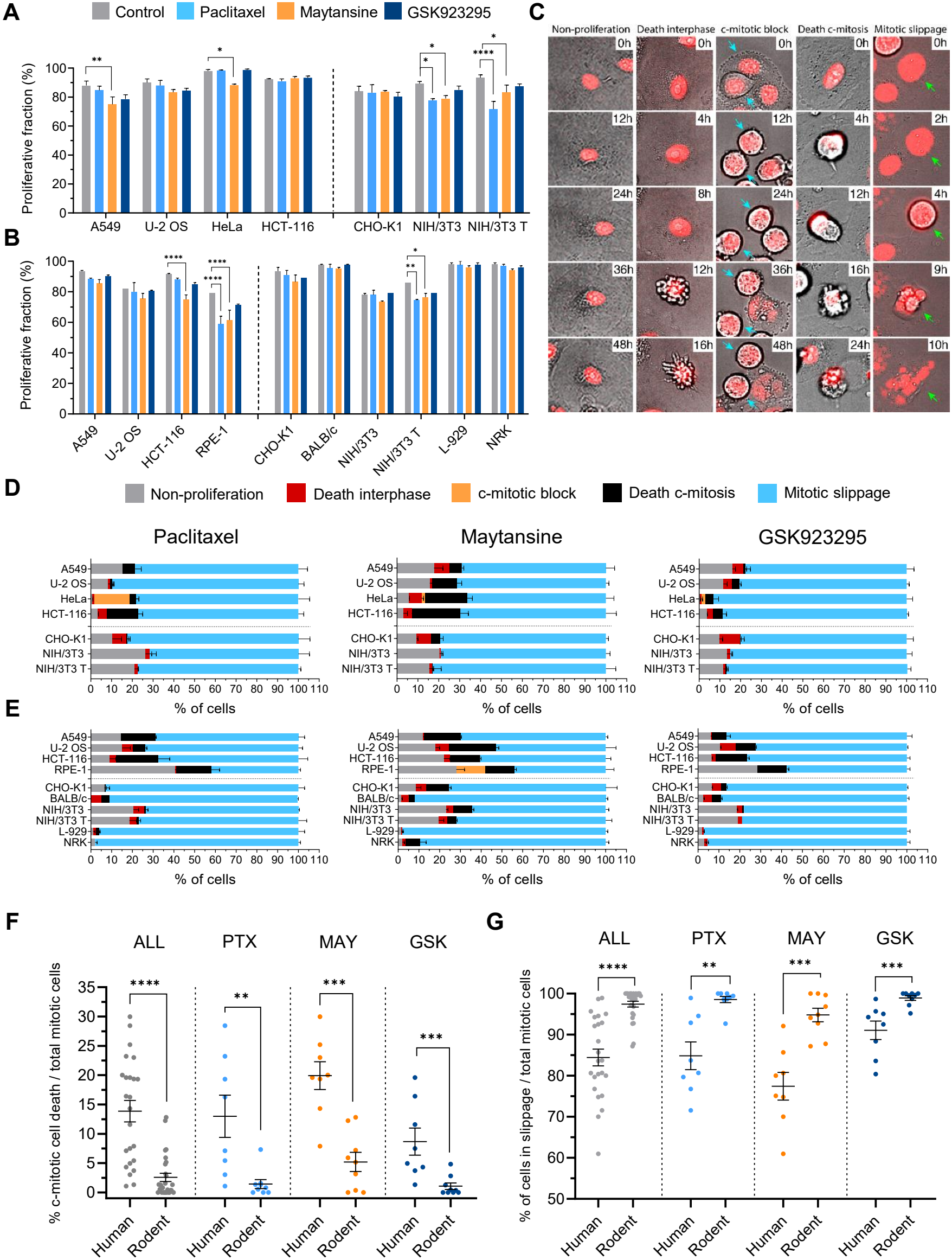
Differential cell states and sensitivity to antimitotic treatments between human and rodent cell lines. Control cells (DMSO), and cells treated with paclitaxel (150 nM), maytansine (25 nM) and GSK923295 (50 nM human, 250 nM CHO-K1, 1 μM BALB/c, NIH/3T3, NIH/3T3 T, L-929 and NRK). **(A-B)** Proliferative fraction of control and treated cells. The proliferative fraction (cell proliferation) is represented as the percentage of cells entering mitosis (observation window) over the course of the experiment (48 hours). (A) Cell lines expressing H2B and α-tubulin markers. (B) Cell lines expressing H2B and NLS markers. In each graph: human cell lines (left) and rodent cell lines (right). The proliferating fraction, in all cases, is greater than 80%, with lines such as HeLa and NRK standing out as being close to 100%. It is observed that this proliferating fraction decreases slightly in each of the lines with each treatment. Statistical significance was determined using two-way ANOVA followed by Dunnett’s post-hoc test. **(C)** Representative live-cell time-lapse microscopy images illustrating distinct cell fates: non-proliferation, death in interphase, c-mitotic block, death in c-mitosis, and mitotic slippage. Only phase contrast and H2B-mCherry is shown. Arrows indicate key phenotypic events. **(D-E)** Quantification of cellular states during drug treatment. (D) Cell lines expressing H2B and α-tubulin markers. (E) Cell lines expressing H2B and NLS markers. In each graph: human lines (top) and rodent lines (bottom). It can be seen that human cell lines have a higher percentage of cells dying in c-mitosis compared to rodent lines. **(F-G)** Differential mitotic death and slippage rates between mammalian lineages. Percentage of c-mitotic cell death (F) and mitotic slippage (G) relative to total mitotic cells. Data are presented for combined treatments and each dot represents the mean value of an individual cell line. Statistical significance was determined for both cases using Student’s t-test for ALL, PTX and GSK, and Mann-Whitney test for MAY. (*p < 0.05; **p < 0.01; ***p < 0.001, ****p < 0.0001).

In the antimitotic-treated cells, the predominant outcome in all cell lines (both human and rodent) was to escape prolonged arrest in c-mitosis (mitotic slippage) (Fig 1D, E). However, in stark contrast to control-treated cells, there was a dramatically higher frequency of mitotic cell death in human cells treated with antimitotics versus rodent cells (Fig 1D, E and F). Indeed, in all cases the human cell lines exhibited a higher percentage of cells that died in mitosis compared to the rodent cell lines. Furthermore, this distinct behavior of human cells held true for all three antimitotics. Consistent with this outcome, there was a higher percentage of rodent cells that evaded the SAC with all three treatments (Fig 1D, E and G). To determine whether cell fate following drug-induced mitotic arrest varies between taxonomic groups, we compared pooling all human and all rodent cell lines. Human cells exhibited a significantly higher frequency of c-mitotic cell death than rodent cells (Fig 1F). This inter-lineage difference was consistent when evaluating all drugs combined as well as for individual antimitotic treatments. Conversely, rodent cells displayed a markedly higher tendency to undergo mitotic slippage compared to human cells across all treatment conditions, with rodent cells routinely exceeding 95% slippage (Fig 1G). Together, these data demonstrate clear species-specific differences in cell fate response to antimitotic drugs. The percentages of non-proliferating cells and cells dying in interphase with all three antimitotics did not vary significantly between human and rodent cell lines (Fig 1D, E). Therefore, the increased frequency of cell death in the human cells treated with antimitotics is specific to mitosis.

We also compared the transformed and immortalized cell lines. In control-treated cells, both the hTERT-RPE1 (human) and NIH/3T3 (mouse) cell lines had higher percentages of non-proliferating cells compared to the transformed cell lines (Fig 1D, E). However, the immortalized rat line (NRK-52E) exhibited one of the highest proportions of proliferating cells among the cell lines studied here (Fig 1B, E). To evaluate SAC evasion, we quantified cell fate strictly within the proliferating cell population that entered mitosis. When excluding non-proliferating cells, the majority of mitotic cells in both transformed and immortalized lines underwent mitotic slippage upon each treatment. Specifically, mitotic slippage accounted for 70% to 90% of mitotic outcomes in human cell lines (including immortalized hTERT RPE-1) and reached 95% to nearly 100% in rodent cell lines (such as immortalized NIH/3T3), showing that SAC evasion rates remain high regardless of transformation status but are consistently higher in rodent than human cell lines (Fig 1D, E). There was no clear difference in the frequency of mitotic cell death comparing the immortalized and transformed cells.

### Rodent cells induce mitotic slippage dramatically faster than human cells treated with antimitotics

When cells were treated with paclitaxel, maytansine or GSK923295, despite their distinct mechanisms of action in perturbing chromosome biorientation, the SAC was activated transiently and then most cells escaped mitotic arrest. We asked if human and rodent cells differ in these kinetics by quantifying the time from nuclear envelope break down (NEBD) to mitotic exit (Fig 2A-D).

**Figure 2.**
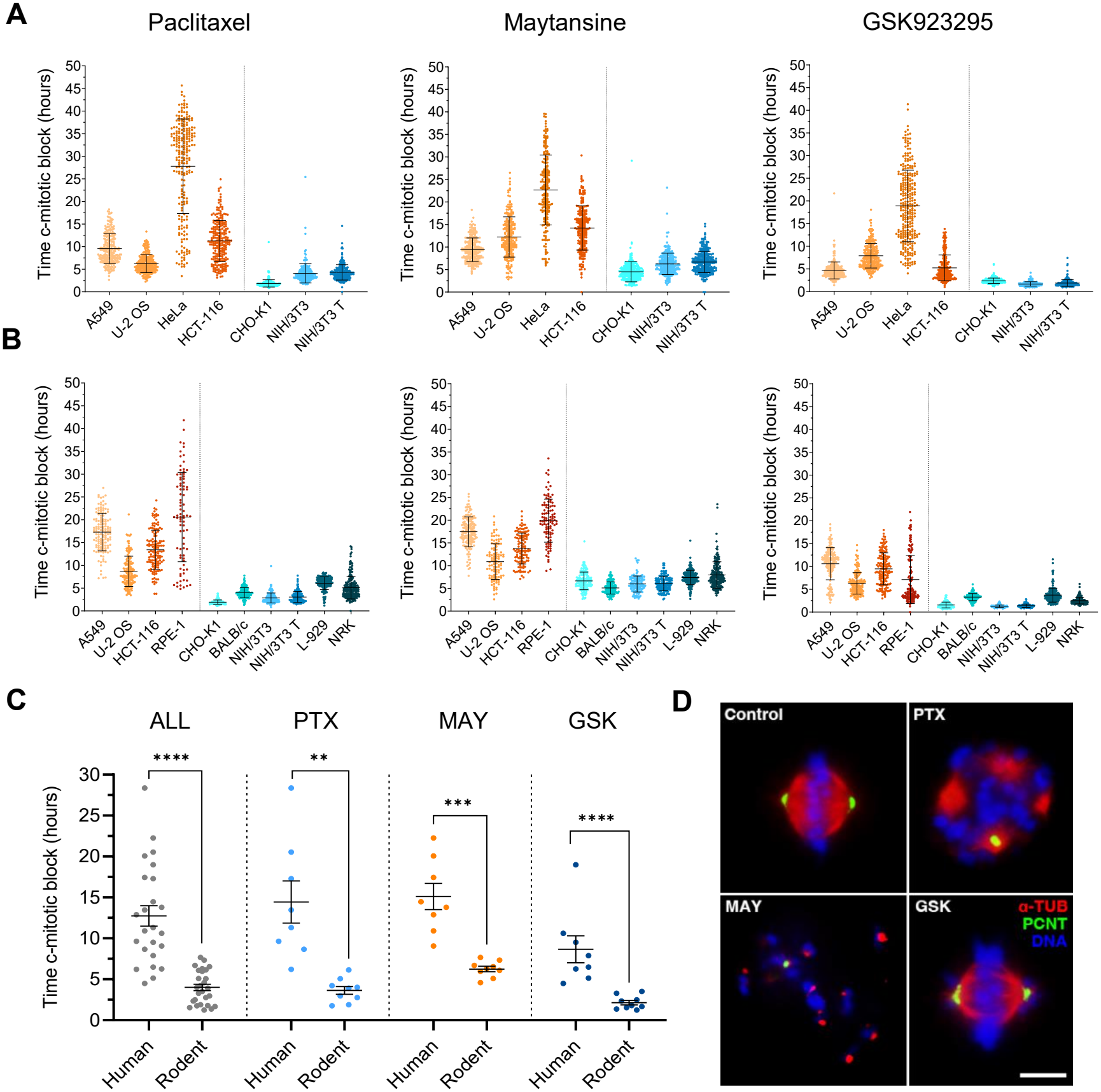
Time to mitotic slippage is drastically faster in rodent cells treated with antimitotics than human cells. Control cells (DMSO), cells were treated with paclitaxel (150 nM), maytansine (25 nM) and GSK923295 (50 nM human, 250 nM CHO-K1, 1 μM BALB/c, NIH/3T3, NIH/3T3 T, L-929 and NRK). **(A-B)** Quantification of the duration of c-mitotic block (hours) in single cells treated with antimitotic drugs between human and rodent cell lines. (A) Cell lines expressing H2B and α-tubulin markers. (B) Cell lines expressing H2B and NLS markers. In each graph: human cell lines (left-warm colors) and rodent cell lines (right-cool colors). Each dot represents the duration of c-mitotic block for a single cell. Despite the wide variation between lines and antimitotic agents, rodent cell lines evade mitotic arrest considerably more rapidly than human cell lines. **(C)** Mean duration of c-mitotic arrest (hours) compared between human and rodent taxonomic groups across all combined treatments. Each dot represents the mean value of an individual cell line. Statistical significance was determined for both cases using Student’s t-test for ALL, PTX and MAY, and Mann-Whitney test for GSK. (*p < 0.05; **p < 0.01; ***p < 0.001, ****p < 0.0001). **(D)** Representative indirect immunofluorescence images of A549 cells under control conditions or treated with paclitaxel (PTX; 150 nM), maytansine (MAY; 25 nM), or GSK923295 (GSK; 50 nM). The immunolocalization is for α-tubulin (α-TUB-red) and pericentrin (PCNT-green), also mitotic chromosomes were stained with DAPI (DNA-blue). Control cell form normal bipolar spindle with bioriented chromosomes at the metaphase plate, whereas with GSK923295 chromosome congression defects appeared near the poles. Paclitaxel induces multipolar spindles with large non-functional poles, while maytansine completely disappeared spindle poles. Across all tubulin-targeting treatments, pericentrin becomes delocalized. All images were acquired at the same magnification (100x, NA 1.46). Scale bar: 5 µm.

The most striking result of this analysis was the consistently short time to mitotic exit in all of the rodent cells compared to human (Fig 2A, B and Supplementary Figure S9A-S9D). This was the case with all three antimitotic drugs and was highly significant (p < 0.0001). There was considerable variation between cell lines, and also between antimitotic agents, but the rodent cells always evaded the SAC faster than human (Fig 2A, B and Supplementary Figure S9A-S9D). Indeed, even when comparing the fastest human cell line (U-2 OS) and the slowest rodent cell line (NIH/3T3 T) in evading the SAC among the drugs that affect tubulin dynamics, the increased arrest time was still ∼50% with paclitaxel. Furthermore, the drugs acting directly on microtubules resulted in a longer c-mitosis than the chromosome congression inhibitor (GSK923295). Grouping cell lines by taxonomic groups further highlighted this difference, confirming a statistically significant reduction in duration of the arrest in rodent cells both across all pooled antimitotic conditions and for each treatment individually (Fig 2C). While human cells sustained c-mitotic arrest for an average of 10–15 hours depending on the agent, rodent cells rapidly evaded the checkpoint within 2–5 hours. Representative immunofluorescence images illustrate the spindle and chromosome alignment defects underlying this mitotic block across treatments (Fig 2D, more detailed cytological effects are shown in Supplementary Figure S3 and 4). Control cells display a normal bipolar spindle with bi-oriented chromosomes at the equatorial plate, whereas GSK923295-treated cells retain a bipolar spindle but exhibit chromosome congression defects near the poles due to CENP-E inhibition. Conversely, microtubule-targeting agents severely disrupt spindle integrity, where paclitaxel induces multipolar spindles with large non-functional poles and maytansine causes complete pole loss, leaving tubulin as discrete dots at centromeres. Across all tubulin-targeting treatments, pericentrin becomes delocalized relative to tubulin poles. Despite line-to-line variation, rodent cells evaded the SAC faster than human cells. Surprisingly, human control-treated cells also consistently had a longer mitosis than rodent cells (Supplementary Figure S8C-S8E). There were no consistent differences comparing transformed and immortalized cell lines. Altogether, this analysis revealed vastly increased SAC engagement duration in human versus rodent cells, independent of transformation status.

### Human and rodent cells make similar decisions regarding formation of micronuclei or restitution nuclei following mitotic slippage

In the control cells, all cell lines (both human and rodent) formed two daughter cells with normal nuclei morphology following cell division (Supplementary Figure S8F-S8G and movie 3). In cells treated with antimitotic drugs, after mitotic slippage, cells either became multinucleated or generated restitution nuclei ^30,60^ (Fig 3A, S5 and S6). The difference between these nuclear aberrations was sometimes clear, but in other cases it was subtle because some restitution nuclei were composed of a main nucleus with micronuclei attached or fused to it (e.g., Supplementary Figure S5E). With this in mind, we classified cells according to the classical cytological definitions to quantify outcomes after mitotic slippage (Fig 3A, more detailed cytological effects shown in Supplementary Figure S5, 6). The overall conclusion from this analysis is that there were no consistent differences between human and rodent cells that applied to all three antimitotics. However, there were some specific differences when considering individual treatments, species and cell lines (Fig 3B, C).

**Figure 3.**
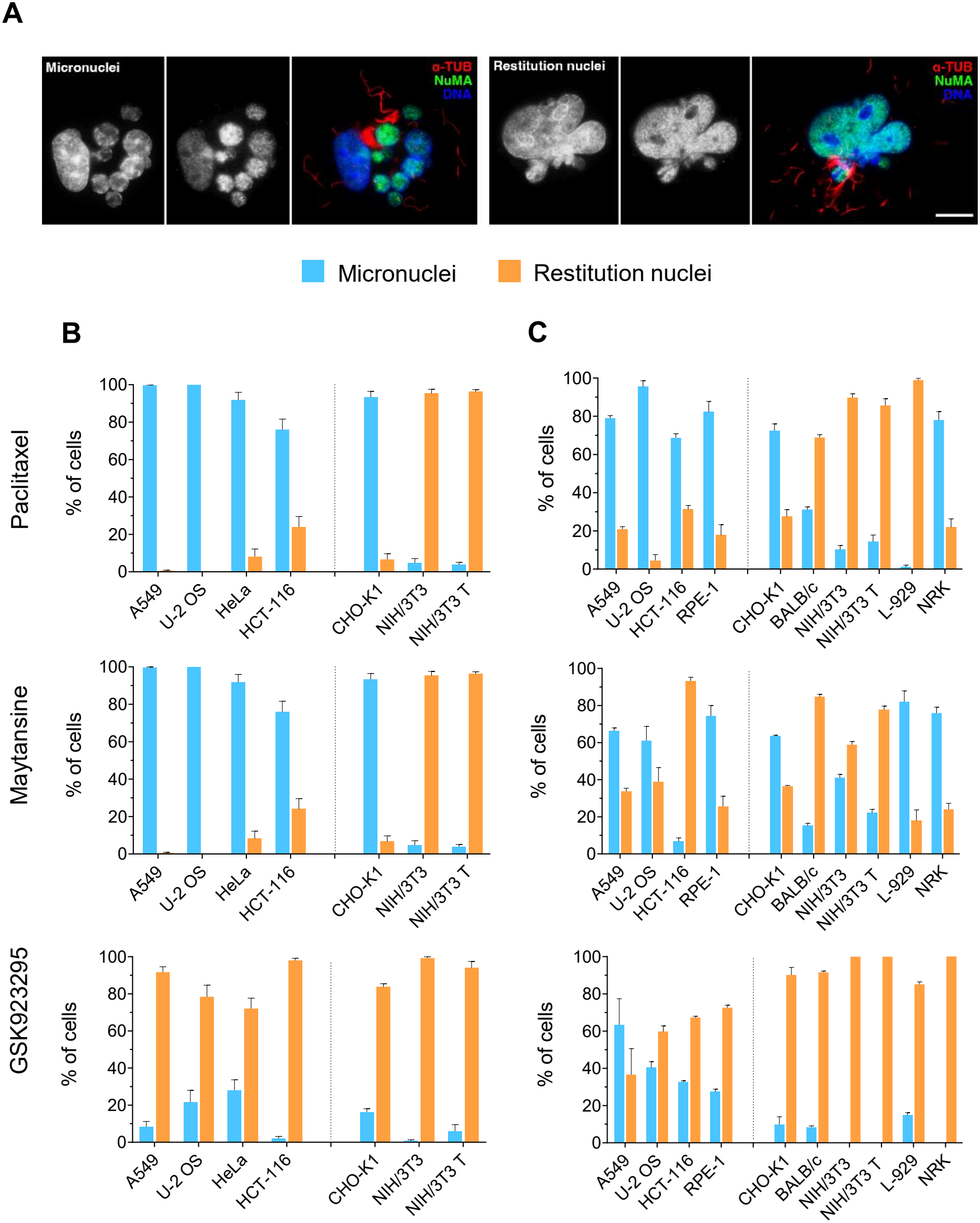
Formation of micronuclei or restitution nuclei during treatment with antimitotics. **(A)** Representative indirect immunofluorescence images of A549 cells treated with maytansine (25 nM). The immunolocalization is for α-tubulin (α-TUB-red) and NuMA (green); also, mitotic chromosomes were stained with DAPI (DNA-blue). Although differentiating micronuclei from restitution nuclei can be difficult, nuclear aberrations were simplified into these two categories. Micronucleated cells contain multiple individualized micronuclei of different sizes, while restitution nuclei show aberrant nuclear morphology. NuMA immunolocalization demonstrated variable protein signal intensity across micronuclei, potentially indicating functional defects. All images were acquired at the same magnification (100x, NA 1.46). Scale bar: 10 µm. **(B-C)** Quantification of the percentage of cells forming micronuclei or restitution nuclei in each cell line treated with antimitotic drugs between human and rodent cell lines. Treatment with paclitaxel (150 nM), maytansine (25 nM) and GSK923295 (50 nM in human cells, 250 nM in CHO-K1, 1 μM in BALB/c, NIH/3T3, NIH/3T3 T, L-929 and NRK). (B) Cell lines expressing H2B and α-tubulin. (C) Cell lines expressing H2B and NLS markers. In each graph: human cell lines (left) and rodent cell lines (right). It can be seen that mouse lines have a greater tendency to generate restitution nuclei, whilst the other lines (human, hamster and rat) preferentially generate cells with micronuclei.

With paclitaxel, all human, hamster and rat cell lines had a higher percentage with micronuclei than all of the mouse cell lines. With maytansine, human cells largely generated micronuclei (except HCT-116) as did hamster and rat cells, while mouse cells largely generated restitution nuclei (except L-929). With the CENP-E inhibitor, the majority of all cell lines generated restitution nuclei, but all human lines had a significant percentage of micronucleated cells, this being much lower in rodents. There were no clear differences between immortalized and transformed cells with any of the treatments (Fig 3).

Altogether, there was a greater tendency for human, hamster and rat cells to generate micronuclei than mouse cells. This is of interest for future studies of micronuclei and restitution nuclei because these data can direct the selection of appropriate cell lines and species depending on the type of analysis to be performed.

### Micronucleus formation and collapse are generally more prominent in human versus rodent cells treated with antimitotics

One explanation for the proliferation-rate paradox is that micronuclei have envelopes prone to collapse ^34^, which can affect cell fates. For example, exposure of genomic DNA to the cytosol triggers the cGAS-STING pathway leading to synthesis of type 1 interferons. This is clinically relevant because, *in vivo*, the immune system has a bystander effect on cells surrounding micronucleated cells. It was therefore important to quantify if human and rodent cells treated with antimitotics differ in micronucleus dynamics. To achieve this, we utilized cell lines with co-labelled mCherry-H2B and eGFP-3xNLS (H2B/3xNLS) so that the dynamics of micronucleus collapse and reconstitution could be quantified over time (Fig 4A). When a micronucleus collapses (loss of nuclear envelope integrity), the NLS labelling is quickly lost and if the micronucleus reconstitutes its nuclear envelope (recovery of nuclear envelope integrity), the 3xNLS signal is recovered within the micronucleus (Fig 4A). Figure 4B and movie 4 show an example of a U-2 OS cell treated with paclitaxel. Following mitotic slippage, this cell contained micronuclei of varying sizes. Over time, some micronuclei collapsed (white arrows) and only the histone H2B label remained visible (blue arrows, Fig 4B).

**Figure 4.**
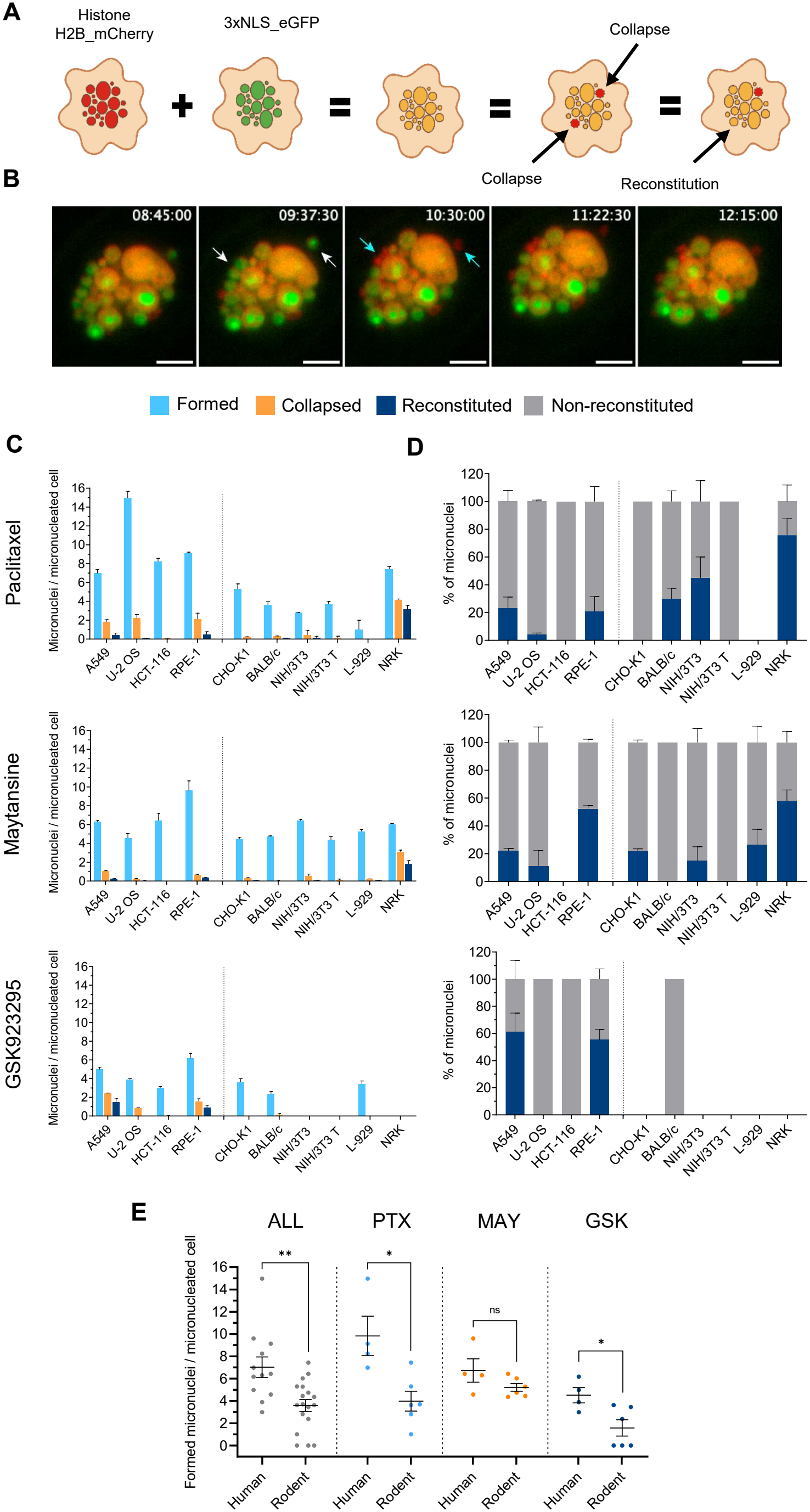
Micronuclei nuclear envelope dynamics comparing human and rodent cell lines. **(A)** Schematic representation of the model expressing histone H2B_mCherry (chromatin) and 3xNLS_eGFP (nuclear envelope integrity). Loss of nuclear green fluorescence signal indicates nuclear envelope collapse, whereas re-accumulation of signal marks nuclear envelope reconstitution. **(B)** Time-lapse imaging of micronuclei collapse and reconstitution events (movie 4). Representative U-2OS live-cell fluorescence images showing micronuclei dynamics in a cell treated with 150 nM paclitaxel. White arrows shows intact micronuclei undergoing nuclear envelope collapse (loss of GFP signal); blue arrows indicate subsequent nuclear envelope reconstitution events. In some cases, the micronuclei regain the nuclear envelope and the NLS signal. Scale bar: 10 µm. **(C-E)** Treatment with paclitaxel (150 nM), maytansine (25 nM) and GSK923295 (50 nM in human cells, 250 nM in CHO-K1, 1 μM in BALB/c, NIH/3T3, NIH/3T3 T, L-929 and NRK). **(C-D)** In each graph: human cell lines (left) and rodent cell lines (right). (C) Number of micronuclei formed, collapsed and reconstituted per micronucleated cell across human and rodent cell lines treated with paclitaxel, maytansine and GSK923295. (D) Percentage of reconstitution of total collapsed micronuclei per cell line under each drug treatment condition. (E) Quantification of formed micronuclei per micronucleated cell compared between human and rodent taxonomic groups across all combined treatments. Each dot represents the mean value of an individual cell line. Statistical significance was determined for both cases using Student’s t-test for ALL, PTX and MAY, and Mann-Whitney test for GSK. (*p < 0.05; **p < 0.01; ***p < 0.001, ****p < 0.0001).

Using this system, we found that the number of micronuclei generated per cell following slippage varied considerably, but paclitaxel and maytansine produced more micronuclei per cell than GSK923295. There were two major differences consistent between human and rodent cells. When comparing each human versus each rodent cell line treated with the three antimitotics, the human cells produced more micronuclei per cell (Fig 4C). Grouping cell lines into human and rodent lineages revealed a significantly higher frequency of formed micronuclei per micronucleated cell in human models across all conditions pooled, as well as under paclitaxel and GSK923295 treatments (Fig 4E). However, no statistically significant difference between lineages was observed with maytansine. Furthermore, on average two micronuclei collapsed per cell in human cell lines, compared with fewer than one in rodent cell lines. For example, in U-2 OS cells treated with paclitaxel, the average number of collapses was ∼2.5 micronuclei/cell (16% of micronuclei). In A549 cells treated with GSK923295, ∼40% of micronuclei collapsed. In CHO-K1 cells treated with maytansine, only 6% collapsed. Rat NRK-52E cells were an outlier, with high percentages of micronucleus collapse and reconstitution, ∼50% with paclitaxel and maytansine (Fig 4C). There were no consistent differences between human and rodent cells in the percentage of micronuclei that were able to reconstitute after collapse (Fig 4D). Considering all these criteria, number of micronuclei/cell and the percentages of collapse and reconstitution, there were no consistent differences between transformed and immortalized cell lines.

### Following mitotic slippage, cell death is prominent in human but not in rodent cells which instead re-enter mitosis

We have quantified, in control cells, the fate of each of the two daughter cells following cell division and have found no differences between species; rather, it depends more on the cell line (Supplementary Figure S8H-S8I). Regardless of whether micronuclei or restitution nuclei are formed following mitotic slippage, cells undergo different fates. We distinguished between cells that (1) did not proliferate (remained morphologically unchanged and were presumably arrested in G1), (2) died either by necrosis or apoptosis, or (3) were able to enter a second mitosis. We observed two significant differences comparing individually human and rodent cells. Firstly, with all three drugs, the vast majority of human cells were unable to enter a second mitosis, whereas a significant fraction of rodent cells did have that capacity (Fig 5A, B). Secondly, the percentage of cells that died in interphase following the prolonged arrest in c-mitosis was far higher in human cells than rodent cells (Fig 5A, B). Grouping the cell lines into human and rodent lineages statistically confirmed these observations (Fig 5C, D). The percentage of cells capable of entering a second round of cell division post-slippage was significantly higher in rodent lines compared to human lines, which were practically unable to re-enter mitosis across all conditions (Fig 5C). Conversely, human lineages exhibited a strikingly higher rate of post-slippage cell death than rodent cells across all drugs individually and combined (Fig 5D). To analyze the temporal kinetics of cell death following mitotic evasion, we generated post-slippage survival curves for human and rodent lineages (Fig 5E–H). Rodent cells displayed sustained, high post-slippage survival rates, with over 85–90% of cells remaining viable throughout (Fig 5E). In contrast, human cells underwent rapid post-slippage cell death, with survival dropping sharply within the first 10 hours and plateauing near 50–60% across all conditions (Fig 5E). This lineage-dependent disparity in survival dynamics was consistently observed regardless of the specific drug mechanism, holding true for paclitaxel (Fig 5F), maytansine (Fig 5G) and GSK923295 (Fig 5H). Therefore, there are drastic differences in cellular programming after mitotic slippage in human versus rodent.

**Figure 5.**
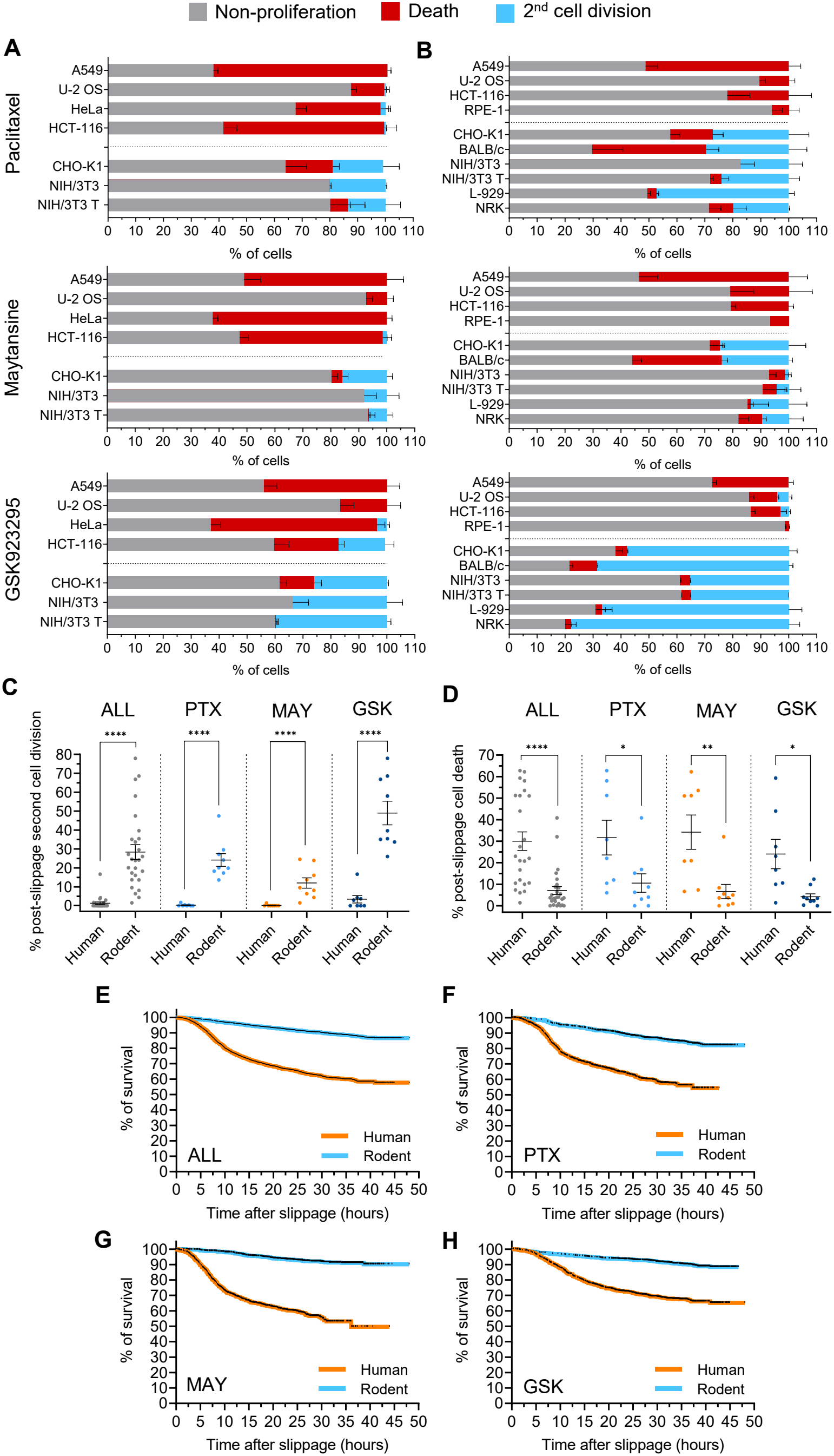
Post-slippage cell fate choices and survival kinetics in human and rodent cell lines under antimitotic treatments. Cells were treated with paclitaxel (150 nM), maytansine (25 nM) and GSK923295 (50 nM in human cells, 250 nM in CHO-K1, 1 μM in BALB/c, NIH/3T3, NIH/3T3 T, L-929 and NRK). **(A-B)** Cellular fates following mitotic slippage between human and rodent cell lines. (A) Cell lines expressing H2B and α-tubulin markers. (B) Cell lines expressing H2B and NLS markers. In each graph: human lines (top) and rodent lines (bottom). **(C-D)** Quantification of the percentage of cells undergoing a second cell division (C) or post-slippage cell death (D) relative to total slipped cells in human versus rodent taxonomic groups across all combined treatments. Each dot represents the mean value of an individual cell line. Statistical significance was determined using Student’s t-test for GSK and Mann-Whitney test for ALL, PTX and MAY for post-slippage second cell division (C) or Mann-Whitney test for post-slippage cell death (D). (*p < 0.05; **p < 0.01; ***p < 0.001, ****p < 0.0001). Rodent cell lines are more capable of completing a second cell cycle during the course of the experiment, after evading c-mitotic arrest, whilst human cell lines are more likely to die following evasion. **(E-H)** Post-slippage survival kinetics. Kaplan-Meier survival curves showing the percentage of survival of human and rodent lineages following mitotic slippage. Individual cells were tracked continuously from the exact time of mitotic exit (slippage, t=0) until cell death or until the end of the live-cell imaging experiment (up to 48 hours total duration). Curves are shown for all combined treatments (E; ALL) and for individual compounds (F, PTX: paclitaxel; G, MAY: maytansine; H; GSK: GSK923295). Note the pronounced, time-dependent decline in human cell viability post-slippage, with survival dropping to ∼50–60% within 48 hours, whereas rodent cells maintain high overall survival (∼90%) across all drug treatments.

In addition, we quantified the duration of the post-slippage new cell cycle, taking mid-prophase of the cell cycle after slippage as the reference end point. In both rodent and human cells, cell cycle duration was longer with all three antimitotics after SAC evasion than in control-treated cells (Supplementary Figure S10A, S10B). This was particularly evident in maytansine-treated CHO-K1 cells where the increase was ∼40%. Therefore, although rodent cells have a much stronger capacity for cell cycle progression after SAC evasion than human cells, there are likely to have been substantial consequences of mitotic slippage that continue to impact cell cycle progression. Finally, we analyzed both the average time to cell death (Supplementary Figure S10C, S10D) and the individual survival curves for each cell line across all three antimitotic treatments following mitotic evasion (Supplementary Figure S10E, S10F). Quantification of the time to death among the subset of cells that died revealed no consistent lineage-specific differences (Supplementary Figure S10C, S10D). However, the single-cell survival curves (Supplementary Figure S10E, S10F) demonstrated that the overall mortality burden within the population is strongly lineage-dependent. Most human cell lines exhibited a steep decline in cumulative survival following slippage. In contrast, rodent cell lines generally maintained high overall survival (>75–90%) throughout the observation period.

## DISCUSSION

For almost a century, cancer research has utilized antimitotic drugs, yet human and rodent cell lines have traditionally been used interchangeably with little regard for species-specific behaviors ^27,43–45,61–64^. This comprehensive study addresses critical limitations in the literature by conducting an in-depth quantitative analysis of multiple human and rodent cell lines using 48-hour live-cell time-lapse microscopy. By directly comparing microtubule-targeting agents (paclitaxel as stabilizer and maytansine as destabilizer) and a chromosome congression inhibitor (GSK923295), the analysis isolates fundamental species-specific divergences in cellular responses from drug-specific mechanisms and variability between individual cell lines and clones.

Some of the papers cited above compared a human cell line and a rodent cell line finding differences in their behavior upon antimitotic treatments. Our data clearly show that comparing between two human cell lines or between two rodent cell lines would have the same outcome: they are always different. So, to be able to unequivocally conclude that human and rodent cell lines have different behaviour upon antimitotic treatments we compared several cell lines from each taxonomic group both separately and jointly, we used three mechanistically different antimitotics, and we even show data about different clones from the same cell lines.

We intentionally selected cell lines with different properties. For example, HeLa has impaired p53 function ^65^ and downregulation of the anti-apoptotic protein Bcl-xL ^66^, unlike other lines in the study such as A549 or U-2 OS that have a higher cytoplasm/nucleus ratio. HCT-116 has a more stable near-diploid karyotype. We included the hTERT RPE-1 human immortalized line with a stable karyotype ^67,68^. The three rodent species (*Mus musculus, Rattus norvegicus* and *Cricetulus griseus*) are the most commonly used in both preclinical experimentation and cell culture, and also included both transformed and immortalized lines; NIH/3T3 T (transformed) can be directly compared with its immortalized parental cell line (NIH/3T3).

The treatments used are of clinical interest. Paclitaxel is widely used in cancer therapy ^17^; maytansine derivatives conjugated with antibodies, such as emtansine and soravtansine ^53,54^, are approved for clinical use, and GSK923295 has been tested in clinical trials ^56^.

The main objective of the study was to compare SAC evasion between human and rodent cells. Thus, it was necessary to monitor each live-cell over a 48-hour period after adding the drugs. We generated an array of clonal cell lines stably tagged with fluorescent proteins that allow direct visualization of the nucleus/chromosomes (histone H2B), the microtubule cytoskeleton/spindle (α-tubulin) and the integrity of the nuclear envelope in micronuclei (3xNLS) in addition to employing brightfield microscopy to reveal information about entry and exit from mitosis, apoptosis, etc. We individually followed a total of 100 cells per replicate, per cell line, per each treatment, unlike most studies in which the total number of cells counted is usually much lower and experimental replicas are lacking.

Comparing the cell lines under control conditions revealed small populations of cells that did not proliferate and an even smaller fraction that died in interphase, but these frequencies differed more between cell lines than between species of origin (Supplementary Figure S8A, S8B). There were also differences in average cell cycle duration (Supplementary Figure S10A, B). Both human and rodent lines have a small percentage of cells with aberrant divisions, defined as those generating binucleated cells, with chromosomal bridges in anaphase, lagging chromatids, acentric fragments, and multipolar spindles (Supplementary Figure S8F, S8G). Again, these parameters were not attributable to inter-species differences, rather they were intrinsic to each line.

### Fundamental Divergence in Mitotic Slippage and Cell Fate

In the cells treated with antimitotics, even with some variation between cell lines of the same species, strong species-specific differences were clear. Most strikingly, under all tested antimitotic treatments, human cells exhibited a drastically higher frequency of mitotic cell death compared to rodent cells. In stark contrast, rodent cells underwent mitotic slippage to evade prolonged arrest in c-mitosis more frequently and remarkably faster than the human cell lines. Surprisingly, this inter-species difference was not restricted to the drug treated cells; under control conditions (DMSO), the duration of mitosis in human cells was significantly longer (p < 0.0001) than rodent cells (Supplementary Figure S8C-S8E). Thus, the more rapid escape from c-mitotic block in rodent versus human may be due to fundamental differences in key factors regulating mitosis, differences that already exist in controls and are accentuated by antimitotic treatment. Indeed, some evidence suggests that SAC proteins might be expressed at higher levels in human versus rodent cells ^69^. Following mitotic slippage, human cells exhibited a higher frequency of interphase cell death compared to rodent cells.

Conversely, post-slippage survival and second-cycle completion rates were strikingly higher in rodent cell lines.

### What explains these differences between humans and rodents?

Aneuploidy promotes an increase in spontaneous tumorigenesis in carcinogen-induced tumours ^70,71^. A weaker spindle checkpoint, therefore, can contribute to the greater tendency of rodents to develop tumours. Human cells have, over the course of their evolution, developed more robust regulatory mechanisms for mitotic fidelity ^72,73^.

It was previously suggested that human and rodent cell lines (comparing one line from each group) differ in mitotic slippage timing dependent on whether microtubule-stabilizing or destabilizing agents are used ^43–45^. In our study, consistent between all antimitotic treatments, human cells were far less prone to mitotic slippage than rodent cells, revealing that rodent cells have a greater propensity to bypass the SAC independent of the mechanism of spindle perturbation. Other authors proposed that differences in slippage rates scale with the propensity to accumulate intracellular drugs ^46^, hypothesizing that human cell lines accumulate higher internal drug concentrations than rodent cells. However, our cell lines co-labelled with histone H2B and α-tubulin allowed us to directly observe in live-cell imaging the penetrance of the mitotic spindle phenotypes caused by the microtubule stabilizing and destabilizing drugs. Therefore, we can exclude the possibility that the differences in mitotic slippage are due to penetrance effects on the mitotic apparatus (movie 1 and 2). Rather, our findings demonstrate that there are intrinsic differences in behavior between human and rodent cells, and that these differences are independent of the antimitotic used. Furthermore, we used sufficiently high drug concentrations to exclude differences in intracellular concentration. For example, in A549 cells (movie 5) the effects on mitosis are similar with 150 nM paclitaxel (used in our experiments) and 20 times less or 100 times higher concentrations (movie 5).

At the molecular level, some studies suggest that the differences between human and rodent cells are due to differences in Mad1 and Mad2 proteins. Mad1 is a component of the SAC sensor. It is localised at unattached kinetochores and recruits Mad2 to form a complex. This Mad1-Mad2 complex induces a conformational change in Mad2, activating Mad2 to form the Mitotic Checkpoint Complex (MCC), which inhibits APC/C ^74^. Over-expressing human Mad1 in mouse cells increased the percentage of mononucleated cells versus cells with micronuclei following nocodazole treatment, as is observed in human cell lines. Although this study did not differentiate between normal mono-nucleated cells and cells with restitution nuclei, they concluded that human Mad1 accounts for different outcomes after mitotic slippage. Given that human Mad1 and rodent Mad1 are 81–84% identical, they sought to identify where the difference between them might be. By expressing human-rodent Mad1 chimeras, they found that the N-terminal end of human Mad1 can function to increase SAC duration ^69^ . In another study ^72^, they generated Mad2 heterozygous (+/-) HCT-116 human cells and Mad2 heterozygous (+/-) mice. They observed reduced mitotic arrest with nocodazole treatment, premature separation of sister chromatids, and a higher frequency of aneuploidy. These same observations were corroborated in a subsequent study in which Mad2 was depleted using RNA interference. There was a decrease in mitotic accumulation with paclitaxel in human cells and reduced spindle checkpoint function ^75^.

The mechanisms by which cells achieve mitotic slippage, however, have not been fully established. One hypothesis suggests that there is weak but continuous APC/C activity that gradually degrades cyclin B until levels fall below a threshold that allows mitotic exit ^15^. Other studies linked overexpression of Mad1 in numerous types of cancer to the formation of ectopic Mad1 foci that sequester Mad2, preventing the formation of the MCC complex ^76^. In light of the data presented here, it will be interesting to perform comparative studies of these molecular mechanisms in human versus rodent cells.

However, though Mad1 and Mad2 differences could account for the difference in SAC engagement, they would not explain further differences in micronuclei formation, post slippage survival or ability to undergo a second mitosis. Thus, there must be a repertory of cell cycle control differences between rodents and humans that would be responsible for all the discrepancies between species described in this paper.

### Possible Mechanisms Underlying the Proliferation Rate Paradox

Numerous studies have linked activation of the immune system via the cGAS-STING ^36^ pathway to the formation and collapse of micronuclei, suggesting that the antitumor activity of antimitotics could be partially explained by the collapse of micronuclei ^37–39^. Here, we quantified the number of micronuclei that collapse per cell across all cell lines and treatments. Human cell lines demonstrated a greater tendency to generate multiple micronuclei per cell compared to mouse cells, which largely generated restitution nuclei. Micronuclear envelope collapse, which was more prominent in human lines, exposes genomic DNA to the cytosol. This exposure can trigger the cGAS-STING pathway, activating the immune system to create a bystander effect that could help to explain the clinical efficacy of antimitotics in tumors with low proliferation rates. Our experiments also revealed that the internal characteristics of micronuclei in multinucleated cells differ from one another (Figs 3, 4). Within the same cell, not all micronuclei are NuMA-positive (Fig S6) and there is currently some controversy surrounding the actual role of the cGAS-STING pathway in cells ^77,78^. This could indicate which MN have a defect in their nuclear envelopes. This discovery could allow future studies to understand the dynamics of collapse.

### Implications for the Preclinical Drug Development Pipeline

The efficacy of chemotherapeutic drugs is crucial for human health. Multiple anti-cancer strategies are employed including the use of antimitotic agents (the first strategy to be used and still one of the most successful against some tumours). The gold-standard for testing new drugs is to first determine the therapeutic index in cell cultures, then *in vivo* in rodent models during pre-clinical studies, including different degrees of humanized mouse models. Unfortunately, discrepancies between the success of experimental drugs in cell cultures, rodent models and ultimately human clinical trials are common. On many occasions, a compound may show promising results in *in vitro* cell culture assays that do not correlate with those observed in animal models, and *vice versa*^42^.

Our results demonstrate that rodent cell lines in culture escape from the mitotic arrest in response to three different antimitotic drugs remarkably faster than human cell lines and that they also have a far greater capacity to successfully enter and complete a new cell cycle than human cells. The rapid evasion of the SAC in rodents indicates weaker mitotic fidelity controls, which may contribute to the higher natural tendency for tumorigenesis compared to humans. We also found that mouse cell lines generate restitution nuclei upon treatment while human, rat and hamster cell lines preferentially generate multinucleated cells which in turn may be critical for signaling the immune system. The profound differences between the behavior of rodent and human cell lines with antimitotic drugs must be taken into account not only when choosing cell lines to be used in cancer research but also when interpreting discrepancies in the course of the clinical trials. These interspecies differences in cell cycle regulation may provide a biological explanation for the frequent discrepancies observed between in vitro cell culture assays, *in vivo* rodent models, and human clinical trials.

Mice are the most widely used animal model in preclinical research ^40^. In recent years, the naked mole-rat (*Heterocephalus glaber*) and the blind mole-rat (*Nannospalax galili* and *Spalax judaei*) have been considered new model species for research. Rodents have an average lifespan of 3-4 years, but mole rat species have an average lifespan of 21-30 years and develop fewer neoplasms ^79,80^. Furthermore, in a study comparing coding sequences across various rodent and human species, it was observed that in species such as mouse, rat, hamster and gerbil (all of which have short lifespans and high proliferation rates), the genes involved in regulating the cell cycle and proliferation show a more rapid evolution compared to longer-lived species such as mole rats, whose pathways are more similar to those of humans ^81^. In light of the distinct cell cycle responses to clinically relevant anti-mitotic drugs revealed here between rodents and human, it will be important to assess new pre-clinical model organisms as a critical factor in future drug development pipelines. In this context, it will be important to perform comprehensive quantitative studies of the kinetics of mitotic slippage as we have done here.

## MATERIAL AND METHODS

### Cell lines

All the parent cell lines (Supplementary Table 1) used were obtained from the American Type Culture Collection (ATCC) (Manassas VA, USA), with the exception of the NRK-52E cell line, which was provided by Cytion (Heidelberg, Germany). The cell lines were grown at 37°C in a humified 5% CO_2_ incubator and cultured in Dulbecco’s modified Eagle medium (DMEM) (Thermo Fisher Scientific, Waltham, USA) medium supplemented with 10% fetal calf serum (FCS), (Thermo Fisher Scientific) with the exception of the NIH/3T3 cell line, which required 15% donor bovine serum (DBS) (Thermo Fisher Scientific), also we added 2 mM L-glutamine, 100 µL/mL penicillin, 100 µg/mL streptomycin and 1 mM sodium pyruvate. To maintain the cell cultures, the culture medium was removed and 1 mL of trypsin-EDTA was added to incubate for 1–5 minutes at 37°C and 5% CO_2_, depending on the cell line. Depending on the cell line, the culture was passaged every 2–4 days into a new plate containing fresh complete medium, and the cells were diluted from a 1:3 ratio for cell lines with slower proliferation to a 1:20 ratio for those that proliferate more actively. Cell lines were authenticated and certified contamination-free by the suppliers, and regularly (3 months) tested for mycoplasma by our institutional cell culture facility.

Basic cytogenetic analysis shows that the chromosomes of the two groups of cell lines are clearly different (Supplementary Figure S11A-S11L). Human cell lines mostly have metacentric and submetacentric chromosomes (Supplementary Figure S11A-S11E), whilst in mice all chromosomes are acrocentric (Supplementary Figure S11G) though Robertsonian fusions (Supplementary Figure S11H-S11J) may be found in some species and some of our cell lines. In the case of the rat (Supplementary Figure S11K) and the Chinese hamster, there is a mixture of chromosome morphologies (from metacentric to acrocentric). CHO-K1 (Supplementary Figure S11F) is also characterized by the presence of extremely long and thin metacentric chromosomes compared with other species.

### Antimitotic Drugs

Paclitaxel (Taxol^®^) was obtained from Cayman Chemical (Ann Arbor, MI, USA); maytansine was provided by the group led by Professor Karl-Heinz Altmann (ETH Zúrich, Switzerland); GSK923295 was purchased from Selleckchem (Houston, TX, USA) and nocodazole was obtained from Sigma-Aldrich (St. Louis, MO, USA). All were prepared in DMSO-d_6_ following the manufacturer’s instructions in each case.

### Plasmids

The plasmids required for this study were obtained from Addgene (Watertown, MA, USA). For direct cell transfection, we used: pIRESneo_eGFP-alpha-Tubulin (RRID: Addgene_12298), pH2B-mCherry-IRES_puro2 (RRID: Addgene_21045), H2B-GFP (RRID: Addgene_11680) and pEGFP-C1 EGFP-3xNLS (RRID: Addgene_58468). To produce other plasmids of interest, we used: EGFP-BAF (RRID: Addgene_101772) and pPyCAG-tagBFP-3xNLS-IRES-Hph (RRID: Addgene_183608). Geneious Prime version 2022.2.1 was used for design and the *in silico* generation of other necessary plasmids (H2B-mCherry_G418R; mCherry-3xNLS-IRES_hygR; eGFP-3xNLS-IRES_bsdR). Designed oligonucleotides were purchased from CondaLab (Torrejón de Ardoz, Madrid, Spain) (Supplementary Table 2).

To generate the H2B-mCherry_G418R plasmid, the plasmid RRID: Addgene_12298 was used as the vector, and the H2B-mCherry insert (RRID: Addgene_21045) was cloned using NheI and NotI restriction enzymes (New England BioLabs, Ipswich, MA, USA).

To generate the mCherry-3xNLS-IRES_hygR plasmid, the mCherry fragment (RRID: Addgene_21045) and the 3xNLS fragment (RRID: Addgene_183608) were amplified using high-fidelity KOD DNA polymerase (Novagen, Darmstadt, Germany) in accordance with the manufacturer’s protocol using oligonucleotides 1 and 2 for mCherry and 3 and 4 for 3xNLS fragment. The individual fragments were fused via fusion PCR using oligonucleotides 1 and 4 and the PrimeSTAR HS DNA polymerase (Takara Bio, Kusatsu, Shiga, Japan) in accordance with the manufacturer’s instructions and based on the protocol established by Oakley ^82^. The fusion fragment was cloned into RRID: Addgene_183608 plasmid using XhoI and NotI restriction enzymes (New England BioLabs).

To generate the eGFP-3xNLS-IRES_bsdR plasmid, the eGFP fragment (RRID: Addgene_12298) and the 3xNLS fragment (RRID: Addgene_183608) were amplified using KOD high-fidelity DNA polymerase (Novagen) according to the manufacturer’s protocol, using oligonucleotides 1 and 2 for eGFP and 3 and 4 for the 3xNLS fragment. The individual fragments were fused via fusion PCR using oligonucleotides 1 and 4 and PrimeSTAR HS DNA polymerase (Takara Bio), in accordance with the manufacturer’s instructions and based on the protocol established by Oakley ^82^. The fusion fragment was cloned into plasmid RRID: Addgene_183608 using the restriction enzymes XhoI and NotI (New England BioLabs). In the construct that was generated (eGFP-3xNLS-IRES_hygR), it was necessary to change the selection antibiotic resistance. To generate blasticidin resistance, the IRES fragment (RRID: Addgene_183608), the blasticidin resistance gene (RRID: Addgene_101772) and the 3’ UTR fragment (RRID: Addgene_183608) were amplified as described above, using oligonucleotides 5 and 6 for IRES, 7 and 8 for blasticidin, and 9 and 10 for 3’UTR. The three fragments were fused using oligonucleotides 5 and 10 in the same manner described above. The fusion fragment was cloned into the eGFP-3xNLS-IRES_hygR construct using KpnI and BamHI restriction enzymes (New England BioLabs).

In all cases, the ligation reaction was performed using Takara 2.1 kit in accordance with the manufacture’s instructions and transformation of thermocompetent DH5α bacteria using the Hanahan method ^83^. The resulting plasmid was verified by sequencing according to Secugen’s instructions (Madrid, Spain). The chromatograms for each sample, resulting from the sequencing, were visualized using Chromas 2.6.6 software (RRID:SCR_000598).

### Titration of selected antibiotics

All cell lines were treated with the corresponding eukaryotic selection antibiotics, whose resistance genes were encoded in the plasmids used, with the aim of subsequently selecting the positive clones that had incorporated the plasmid of interest. To do this, the cells were seeded in twelve-well plates at an initial density adjusted according to the antibiotic to be tested. After 24 hours of incubation, the corresponding antibiotic was added in an increasing range of concentrations adjusted for each antibiotic as described in the literature. From that point on, the plates were monitored daily using phase-contrast microscopy until the minimum concentration capable of inducing the death of 95% of the cells was determined (Supplementary Table 3).

### Cell transfection

Depending on the cell line, transfection was carried out using Lipofectamine 3000 (Thermo Fisher Scientific) or TransIT-X2^®^ (Mirus Bio, Madison WI, USA). For the cell lines in which lipofectamine was used (A549, U-2 OS, HeLa, HCT-116, CHO-K1, NIH/3T3 and its transformed derivative, BALB/c sv40 and NRK-23E), two tubes were prepared with 750 µL of Opti-MEM. In one tube, 25 µL of lipofectamine was added, and in the other, 15 µg of plasmid and 25 µL of P3000 agent. Then the two tubes were combined and thoroughly mixed, and the mixture was incubated for 20 minutes at room temperature. After this time, the mixture was gently added (to avoid disrupting the lipid complexes) to a one P100 culture plate at 70–80% confluency. Finally, the cells were incubated for 24 hours at 37°C and 5% CO_2_. For the cell lines where TransIT-X2 was used (RPE-1 and L-929), the culture medium was replaced with fresh antibiotic-free medium one hour before the procedure. A tube containing 1 mL of Opti-MEM was prepared, to which 10 µL of plasmid at a concentration of 1 µg/µL was added. Then, 20 µL of transfection reagent were incorporated, mixing thoroughly. Finally, the mixture was incubated for 20 minutes at room temperature. After this time, the mixture was gently transferred (to avoid disrupting complexes) to a P100 culture plate at 70–80% confluency. Finally, the cells were incubated for 24 hours at 37°C and 5% CO_2_.

The day after transfection, different dilutions of the transfected cells were performed. The most commonly used dilutions were 1:10 and 1:30, although the dilutions varied depending on the plasmid transfected and the cell line. For more delicate cell lines, such as RPE-1, several transfected plates were used, and a 1:2 dilution was used with conditioned medium. As an example, for a 1:10 and 1:30 dilution, 12 culture plates were prepared with 11 mL of fresh complete medium, six for each dilution. Two tubes were also prepared: one with 9 mL of medium (for the 1:10 dilution) and another with 4 mL (for the 1:30 dilution). Then, 1 mL of trypsin-EDTA was added to the transfected plate to detach the cells. The entire volume was added to the tube containing 9 mL of medium, resulting in a 1:10 dilution. After thorough mixing, 2 mL of this 1:10 dilution was transferred to the tube containing 4 mL of medium, creating a 1:30 dilution. One mL from each of these tubes was then distributed to each plate, completing the dilution plating of all six plates. After a few days, when small clusters of cells appeared on the plates, the previously determined antibiotic concentration was added.

### Isolation and clonal selection

The culture medium was periodically refreshed to remove cellular debris. After a variable period of time (two weeks-two months), depending on the cell line used and the antibiotic, cell clusters consistent with individual clones began to appear. At that point, the clones on the plates were labelled on the outside, and each was examined using fluorescence microscopy on a Leica DM IL LED microscope (Leica Microsystems, Wetzlar, Germany) to screen for and quickly identify those clones exhibiting the desired label. The clones were always examined under the microscope at the highest possible speed, ensuring that the cells were never exposed for more than a few tenths of a second. It is important to note that resistance to the antibiotic does not guarantee the presence of the marker, since during plasmid integration or due to gene silencing processes, some clones may lose expression of the gene of interest.

Once the clones positive for the desired marker were identified, they were isolated and passaged. Generally, 48 clones were isolated per experiment, but in some cases where the success rate of the marker was not very high, more clones were selected. To do this, as many 12- or 24-well plates (depending on the growth robustness of each cell line) were prepared as there were clones to be collected, always in duplicate: one plate for the undisturbed growth of the selected clones, and another identical plate for detailed monitoring by microscopy and subsequent phenotypic analysis. Before isolation, all the medium was aspirated, leaving approximately 1 mL. A 1-cm-diameter hollow steel cylinder with 1-mm-thick walls was placed over each marked clone; one end of the cylinder was coated with vacuum grease to ensure water-tight isolation and adhesion to the plate. Next, 120 µL of trypsin-EDTA was added to each well to detach the cells from the clone. Once all cylinders were in place on the plate, they were incubated at 37°C and 5% CO_2_ for 5 minutes. The entire contents of each cylinder, after carefully pipetting inside to detach the cells, were transferred to one of the duplicate plates, previously prepared with 3 mL of medium and antibiotic. From this plate, 1 mL of the culture was collected before the cells adhered to the plate and transferred to its corresponding duplicate plate with an additional 1 mL of fresh medium and antibiotic. The plates containing the isolated clones were incubated at 37°C and 5% CO₂. After several days of culture, the clones were re-evaluated under a Leica DM IL LED microscope (Leica Microsystems) to confirm their quality. The criteria for the final selection of clones included: proliferation rate, cell morphology, stability and homogeneity of the marker, and the absence of obvious chromosomal aberrations. Six clones (always in duplicate) were selected, and the selection process was repeated. Finally, in all cases, a winning clone was selected for the experiments. The cloning was carried out sequentially. First, the plasmid containing the labelled histone was introduced, and once the desired clone had been obtained, the α-tubulin tag was introduced on one branch and the 3xNLS tag on the other.

### Generation of the NIH/3T3 T cell line

The transformed variant of the NIH/3T3 cell line, which we named NIH/3T3 T, was obtained by inducing loss of contact inhibition. Under standard conditions, the parental line should be cultured without exceeding 60% confluence to maintain this property intact. However, NIH/3T3 cells (labelled with histone H2B-mCherry) were allowed to reach and exceed confluence (>100%) by frequently renewing the medium. After several days, progressive cell death was observed in many of the cultured cells, but some survived and cell mounds began to form, indicative of uncontrolled growth and possible transformation. These clones were individually isolated using the same protocol described in the previous section. Finally, those with transformed characteristics, normal morphology, and continued labelling of the parental line were selected, thus establishing the NIH/3T3 T cell line.

### Immunofluorescence staining

Sterile glass coverslips, 18 mm in diameter, were placed in a 12-well plate, and A549 cells were seeded at a density of 30 000 cells/mL to ensure adequate distribution. After seeding, the cells were incubated for 24 hours at 37°C and 5% CO_2_. The following day, the corresponding experimental treatments were added, maintaining a 0.1% v/v DMSO (vehicle), and the cells were incubated again for 24 hours. The next day, to preserve the cells in mitosis, the plate was gently centrifuged at 500 rpm for 5 minutes. The culture medium was then aspirated, and 1 mL/well of 0.4% PEG 8 000 in PEM buffer (0.1 M PIPES, 2 mM MgCl_2_, 1 mM EGTA at pH 6.8) was added, and the plate was centrifuged again under the same conditions. After removing the previous buffer, pre-extraction was performed by adding 500 µL/well of 0.2% Triton X-100 in PEM buffer for 30 seconds. The previous buffer was then removed, and the cells were fixed during 30 minutes at room temperature, by adding 2 mL/well of 3.7% PFA (Merck, Darmstadt, Germany) in PEM buffer with 1% DMSO. Following fixation, cells were washed quickly with 1 mL/well of PBS followed by two 5-minute washes. To block unspecific binding, cells were incubated with 500 µL/well of 3% PBS/BSA for 30 minutes at room temperature. Cells were then washed one time for 5 minutes with 1 mL/well of PBS and incubated with 500 µL/well of primary antibodies at 37°C during 1 hour. The primary antibodies were diluted in 3% PBS/BSA and used as follows: mouse anti-alpha-tubulin (1:600, Sigma-Aldrich Cat# T9026, RRID: AB_477593), rabbit anti-pericentrin (1:1 000, Abcam Cat# ab4448, RRID: AB_304461) and rabbit anti-NuMA (1:1 000, Thermo Fisher Scientific Cat# PA3-16829, RRID: AB_2267417). After the incubation with primary antibodies, cells were washed quickly with 1 mL/well of PBS followed by two 5-minute washes and incubated with 500 µL/well of secondary antibodies at 37°C during 1 hour.

The secondary antibodies were diluted in 3% PBS/BSA and used as follows: anti-Mouse Alexa Fluor Plus 488 (1:1 000, Thermo Fisher Scientific Cat# A32723, RRID: AB_2633275) and anti-Rabbit Alexa Fluor 555 (1:2 500, Thermo Fisher Scientific Cat# A27039, RRID: AB_2536100). After the incubation with secondary antibodies, cells were washed quickly with 1 mL/well of PBS followed by three 5-minute washes. To stain the cell nuclei, cells were incubated with 3 µM of DAPI (4’,6-diamidino-2-phenylindole) for 30 minutes at room temperature. After this incubation, the cells were washed three times with 1 mL/well of PBS for 5 minutes. For mounting the slides and subsequent viewing and analysis, the coverslips were removed from the wells by using a manually hooked syringe tip and thin forceps and placed on the microscope slides with the cell containing side upwards. To each coverslip 12 µL of glycine buffer were added (0.13 M glycine, 0.2 M NaCl, pH 8.6 in 70% glycerol) as a mounting and preservation medium. Finally, a 22 x 22 mm coverslip was placed on top, and the mount was sealed with clear nail polish.

### Carnoy’s fixation and Giemsa staining

For the chromosomal analysis of the cell lines, on the day prior to fixation, the cells were treated with 0.5 μM nocodazole (a microtubule-destabilising agent) for 16 hours with the aim of accumulating as many cells as possible arrested in c-mitosis. To harvest the cells, the culture medium was aspirated, leaving approximately 3 mL; a vigorous shake-off was performed to detach and separate the mitotic cells. For hypotonic treatment, fixing (Carnoy’s) and staining (Giemsa) the cells we used the protocol previously described in ^84^.

### Microscopy

Time-lapse microscopy experiments consisted of multiwell experiments performed in P12-1.5H (Cellvis, Mountain View, CA, USA) and the single-cell experiments in 35 mm Ø μ-Dishes (ibidi, Gräfelfing, USA), both with glass bottoms. To prepare the multiwell plates from P100 plates of each cell line, 1 mL of trypsin-EDTA was added for washing, removed, and then another 1 mL of trypsin-EDTA was added to each culture plate. The plates were incubated at 37°C and 5% CO_2_ for 1–5 minutes, depending on the cell line. After cell disaggregation, the entire volume was transferred to a 15 mL tube containing fresh complete medium and centrifuged at 1 000 rpm for 5 minutes. The supernatant was discarded, and the pellet was resuspended in 1 mL of fresh complete medium to determine the cell concentration using a TC20 Automated Cell Counter (Bio-Rad, Hercules, CA, USA). Then, 2 mL tubes were prepared with 1.5 mL of fresh culture medium, and each of the cell lines was seeded at an experimentally optimized density adjusted to its growth characteristics: A549, U-2 OS, HCT-116, hTERT RPE-1, CHO-K1, and L-929 at 30 000 cells/mL; NIH/3T3 at 20 000 cells/mL; HeLa at 15 000 cells/mL; and BALB/c SV40 and NRK at 10 000 cells/mL. The cell suspension was mixed, and the entire volume were added to the corresponding wells. After 48 hours, the corresponding treatments were added, and image acquisition began immediately. Time-lapse experiments were performed on a Leica DMi8 microscope (Leica Microsystems) equipped with a Hamamatsu Flash 4.0 V3 camera (Hamamatsu Photonics, Hamamatsu, Shizuoka, Japan) using LASX software and during imaging, cells were maintained at 37°C and 5% CO_2_ within the heating chamber (Okolab, Pozzuoli, Italy). Multiwell experiments were conducted with a 20x (NA 0.8) objective in a single focal plane, and to avoid phototoxicity, images were acquired every 5 minutes for 48 hours. On the other hand, single-cell experiments were performed using a 63x objective (NA 1.40), acquiring multiple z-stacks up to a total of 12 μm, with an acquisition rate of 1 image every 20–40 seconds for 24 hours. The exposures from the multiwell experiments were subsequently verified in ten-day experiments, with no toxic effects observed in the cells.

Immunofluorescence images were acquired using a Leica DM6000B microscope (Leica Microsystems). Fluorescence microscopy was performed using a Leica DFC360 FX camera (Leica Microsystems), controlled by LASAF software. Epifluorescence images were taken in slightly offset but close z-planes to optimize the specific focus of each marker. For brightfield microscopy, used on Giemsa-stained preparations, the Leica DFC420 C camera (Leica Microsystems), was used with LAS v4.13 software. A 100x (NA 1.46) objective was used for image acquisition.

### Data analysis

In the live-cell time-lapse microscopy experiments, a minimum of 120 cells were manually selected on screen using LASX software for each cell line and experimental condition, from which a total of 100 cells were successfully tracked across all biological replicates. Experiments performed with cell lines expressing H2B and α-tubulin consisted of n=3 biological replicates, whereas assays with H2B and 3xNLS labelling consisted of n=2 biological replicates because scoring of micronuclei and individual micronuclei dynamics is highly time-consuming. Each of the 100 cells was individually tracked manually throughout the entire duration of the experiment. Data for tracking, time-lapse events, classification, micronuclei dynamics and other analyses were obtained using the LASX software interface and Excel templates. Data were graphically represented and statistically analysed using SigmaPlot v.16 software (RRID:SCR_003210). Data normality was assessed using the Shapiro-Wilk test. For comparisons between two groups, two-tailed unpaired Student’s t-tests (for normally distributed data) or Mann-Whitney U tests (for non-normally distributed data) were used. For multiple group comparisons, one-way or two-way ANOVA followed by appropriate post-hoc tests (or Kruskal-Wallis tests for non-parametric data) were performed. Post-slippage cell survival kinetics were evaluated using Kaplan-Meier survival analysis. Specific statistical tests applied for each experiment are detailed in the corresponding figure legends. Data in bar graphs represent the mean ± standard error of the mean (SEM). Scatter plots depict single-cell distributions with horizontal lines representing the mean ± standard deviation (SD) for data shown in Figures 2A and 2B, or the mean ± SEM for all other scatter plot analyses. Significance was considered only when p-values were less than 0.05 (*p < 0.05; **p < 0.01; ***p < 0.001, ****p < 0.0001). The processing and assembly of the microscopy videos was done with the FIJI image processing software (RRID: SCR_002285). The image processing, as well as the final design of the figures, was done using Adobe Photoshop CS5 (RRID:SCR_014199), for the microscope images, and the BioRender (RRID:SCR_018361) website for the schematic diagrams.

### Institutional Review Board (IRB) or Ethics Committee

Not applicable. No animals, Primary Human Cells or Human Embryonic Stem Cells were used in this study.

## Acknowledgements

This work was supported by Grant PID2022-136765OB-I00 (to J.F.D. and J.F.G.A.) and by Grant PID2025-169449OB-I00 (to J.F.D. and M.A.O.) funded by MCIN/AEI/10.13039/501100011033, Ministerio de Ciencia e Innovación, Agencia Estatal de Investigación, and, as appropriate, by “ERDF A way of making Europe”, by the “European Union”. This work was funded by Grant PRE2020-094384 (to B.A.-B.) funded by MCIN/AEI/10.13039/501100011033, Ministerio de Ciencia e Innovación, Agencia Estatal de Investigación, and by "ESF Investing in your future". This work was also supported by the Fundación TATIANA CALL 2020 (to J.F.D. and J.F.G.A.). B.A.-B. was member of the PhD programme in ‘Biochemistry, Molecular Biology and Biomedicine’ at the Faculty of Pharmacy, Universidad Complutense of Madrid.

## Author contributions

**B.A.-B** investigation, formal analysis, data curation, methodology, visualization, conceptualization, writing– original draft, writing – review & editing. **J.F.D** and **M.A.O.** resources, project administration, funding acquisition. **D.J.C.** conceptualization, writing – original draft, writing – review & editing. **J.F.G.-A** investigation, methodology, visualization, conceptualization, supervision, writing – review & editing.

## Conflict of Interest

The authors declare no competing interests.

## Supplementary information

The Supplementary Material document contains Supplementary Tables 1-3, Descriptions of Movies 1-5, Supplementary Figures 1-11 and their associated Figure Legends. Movies 1-4 are in MP4 format.

## Notes

### Competing Interest Statement

The authors have declared no competing interest.

