## Supplemental Material for "Human and rodent cells have drastically different mitotic slippage kinetics and cell fates after chemotherapeutic antimitotic drug treatment"

### SUPPLEMENTARY MATERIAL

**Supplementary Table 1.** Classification of the cell lines used according to species, transformation status and origin. Rodent cell lines are shown in grey.

| Cell line | RRID | Specie | Status | Type |
| --- | --- | --- | --- | --- |
| A549 | CVCL_0023 | *Homo sapiens* | Transformed | Lung adenocarcinoma |
| U-2 OS | CVCL_0042 | *Homo sapiens* | Transformed | Osteosarcoma |
| HeLa | CVCL_0030 | *Homo sapiens* | Transformed | Cervical carcinoma |
| HCT-116 | CVCL_0291 | *Homo sapiens* | Transformed | Colon carcinoma |
| hTERT RPE-1 | CVCL_4388 | *Homo sapiens* | Immortal | Retinal epithelium |
| CHO-K1 | CVCL_0214 | *Cricetulus griseus* | Transformed | Ovarian carcinoma |
| BALB/c SV40 | CVCL_9101 | *Mus musculus* | Transformed | Embryonic fibroblast |
| NIH/3T3 | CVCL_0594 | *Mus musculus* | Immortal | Embryonic fibroblast |
| NIH/3T3 T | | *Mus musculus* | Transformed in this paper | Embryonic fibroblast |
| L-929 | CVCL_0462 | *Mus musculus* | Transformed | Subcutaneus fibroblast |
| NRK-52E | CVCL_0468 | *Rattus norvegicus* | Immortal | Kidney epithelium |

**Supplementary Table 2.** Oligonucleotides designed for the construction of the mCherry-3xNLS-IRES_hygR and eGFP-3xNLS-IRES_bsdR plasmids.

| Code | Sequence (5’ → 3’) |
| --- | --- |
| 1 | AAAAACTCGAGGCCGCCACCATGGTGAGCAAGGG |
| 2 | GGACTACCTGTGGCGCCCTTGTACAGCTCGTCCATGCCG |
| 3 | GGACGAGCTGTACAAGGGCGCCACAGGTAGTCCAAAAAAG |
| 4 | AAAAAGCGGCCGCTTATAATACCTTTCTC |
| 5 | CAGAAGGTACCCCATTGTATGGGATC |
| 6 | CCTTGTGGGTTGTGGCAAGCTTATCATCGTGTTTTTCAAAGGAAAACCAC |
| 7 | CTTTGAAAAACACGATGATAAGCTTGCCACAACCCACAAGG |
| 8 | GTTTAATAGATCATCAATTTCTCGATTAGCCCTCCCACACATAACCAG |
| 9 | GTTATGTGTGGGAGGGCTAATCGAGAAATTGATGATCTATTAAACAATAAAGATGTC |
| 10 | AAAAAGGATCCGCTGGCACGACAGGTTTC |

**Supplementary Table 3.** Minimum concentration of selective antibiotics capable of inducing cell death in 95% of cells. Rodent cells are shown in grey.

| Cell line | Puromycin (µg/mL) | G-418 (mg/mL) | Hygromycin (µg/mL) | Blasticidin (µg/mL) |
| --- | --- | --- | --- | --- |
| A549 | 0.4 | 1.75 | 450 | |
| U-2 OS | 2 | 1 | 125 | |
| HeLa | 0.5 | 1.2 | 700 | |
| HCT-116 | 1 | 2 | 150 | |
| RPE-1 | | 0.8 | | 4 |
| CHO-K1 | 10 | 0.8 | 400 | |
| BALB/c SV40 | 2 | 2 | 300 | |
| NIH/3T3 | 1.25 | 1 | 500 | |
| L-929 | 5 | 0.4 | 200 | |
| NRK-52E | 6.5 | 0.5 | 200 | |

#### Cytological Effects of Antimitotic treatments derived from Detailed Analysis of Immuno-stained Cells (Relating to Supplemental Figures 1-6).

In control cells (DMSO), a loose but organized microtubular network is observed, denser in the perinuclear region, corresponding to the microtubule organizing center (Supplemental Figure S1A and S2A). In contrast, when 150 nM of paclitaxel is added, the number of microtubules increases, they appear more rigid, and thick microtubular bundles are observed (Supplemental Figure S1B and S2B). At 25 nM of maytansine treatment, there is a complete alteration of tubulin dynamics and the microtubular network has almost completely disappeared. To better visualize a more intermediate phenotype, the cells were also treated with 5 nM of maytansine, resulting in a much looser microtubule network than in the control, with far fewer microtubules, which sometimes appear broken (Supplemental Figure S1C, S1D and S2C, S2D). Finally, when the cells were treated with 50 nM of GSK923295, the microtubule network was indistinguishable from that of control cells (Supplemental Figure S1E and S2E). The DNA, stained with DAPI, allows the observation of cell nuclei. Normal-looking nuclei are observed in all treatments, also showing more intense areas corresponding to heterochromatin (Supplemental Figure S1 and S2).

In interphase cells, PCNT is located in the centrosomes, and in some cases this labelling is double, as shown in the control, 25 nM maytansine and in GSK923295, indicating that the centrioles have already duplicated (Supplemental Figure S1). NuMA is localized in the nucleus, but with a different granular distribution compared with DAPI staining, as NuMA is associated with the nuclear matrix and doesn’t bind directly to DNA [85] (Supplemental Figure S2).

In control metaphase cells (DMSO), we can observe a normal bipolar spindle, which ensures that the congression of all chromosomes and biorientation of sister chromatids between the two daughter cells occurs correctly, thereby preventing the appearance of CIN (Supplemental Figure S3A and S4A). In cells treated with paclitaxel and blocked in c-mitosis multiple aberrant poles are generated with a higher density of microtubules and a characteristic comet shape (Supplemental Figure S3B and S4B). Similarly, with 5 nM of maytansine, the cells are multipolar, although the poles that originate are smaller, discrete, and star-shaped. At 25 nM of maytansine, there are hardly any traces of tubulin left, which appears to be located in the kinetochore regions of the chromosomes (Supplemental Figure S3C, S3D and S4C, S4D). However, in contrast, when using the CENP-E inhibitor the mitotic spindle is completely normal (Supplemental Figure S3E and S4E) as it is the interphase cytoskeleton (Supplemental Figure S1E and S2E). In control cells, the chromosomes have bioriented on the equatorial plate through the attachment of spindle microtubules (K-fibers) to the kinetochores of the chromosomes to form the metaphase plate (Supplemental Figure S3A and S4A). In contrast, with paclitaxel and maytansine, they do not follow any type of organization, adopting an aberrant/abnormal distribution, in addition to being more condensed than in the control (Supplemental Figure S3 and S4B-S4D). In the case of GSK923295, those chromosomes that were located closest to the equatorial plate at the start of mitosis have managed to biorient and form a pseudometaphase plate, but those that were further away, due to CENP-E inhibition, cannot congress, remaining near the poles of the bipolar spindle (Supplemental Figure S3E and S4E).

In control mitosis, PCNT is localized at the centrosomes of each of the cell’s poles, as is the case with cells treated with GSK923295 (Supplemental Figure S3A-E). In the case of treatment with drugs that affect microtubules, the formation of aberrant spindles results in the missplacement of centrosomes (Supplemental Figure S3B-S3D). In the cell shown, following treatment with paclitaxel (Supplemental Figure S3B), the larger poles show some PCNT labelling dispersed around the poles, but it is mainly localised at a third, smaller pole (blue arrows); this is similar to what occurs with maytansine, where PCNT is also delocalised and, in the cell shown, appears in only one region (Supplemental Figure S3C, S3D).

In control cells, in mitosis, NuMA exits the nucleus and redistributes to the mitotic spindle, particularly at the microtubule attachment sites to the poles [86] (Supplemental Figure S4A). The same occurs with the CENP-E inhibitor (Supplemental Figure S4E). In the case of paclitaxel and maytansine, NuMA is scattered across the multiple poles that form (Supplemental Figure S4B-S4D), and in the case of 25 nM maytansine, NuMA is localized in regions in coincidence with tubulin microtubule stubs in areas close to the kinetochores, suggesting that the protein continues to play its role as an organiser of the minus ends of the microtubules (Supplemental Figure S4D).

When mitosis ends, daughter cells re-enters interphase, starting the cycle again. The organization of the microtubule cytoskeleton in cells that underwent mitotic slippage is similar as we described previously for premitotic interphase: a loose microtubule network in control cells and in cells treated with GSK923295 (Supplemental Figure S5 and S6A-S6E); cytoskeleton with more microtubules, rigid appearance and thick bundles of microtubules in the paclitaxel treatment (Supplemental Figure S5B and S6B), and cytoskeleton with far fewer microtubules in the two concentrations with the destabilizer maytansine (Supplemental Figure S5C, S5D and S6C, S6D). In the case of nuclei, control daughter cells show a normal nucleus with more pronounced heterochromatin regions (Supplemental Figure S5A and S6A). In the case of treatments, multinucleated cells with micronuclei have been generated by the mitotic slippage, which vary in size and quantity depending on the drug (Supplemental Figure S5B-S5D and S6B-S6D). Restitution nuclei with aberrant shapes may also be generated, as in the case of treatment with GSK923295 (Supplemental Figure S5E and S6E).

Following SAC evasion, the cells may attempt to divide their cytoplasm, but in most cases, they fail to do so, with the result that everything is reintegrated into the same cell. As can be seen, pericentrin marks the centrosomes, which in some cases show an incorrect number (Supplemental Figure S5A-S5E).

In contrast, NuMA is reintegrated into the micronuclei (Supplemental Figure S6A-S6E). Occasionally, as in the case of treatment with paclitaxel (Supplemental Figure S6B), NuMA may not be visualised uniformly in all micronuclei. This may be due to a failure in the re-establishment of the nuclear envelope, such that the micronucleus is unable to incorporate NuMA again, or because, once formed, the nuclear envelope has collapsed; and it may be that the incorrect incorporation of NuMA into some micronuclei is both a cause and a consequence of their impaired functionality; their labelling serving as an indicator of this.

#### Movie 1

Time-lapse microscopy video of the U-2 OS cell line labelled with histone H2B-mCherry and α-tubulin-eGFP. The left panel shows histone H2B, the central panel shows the α-tubulin labelling, and the right panel shows the composite image. The cells were treated with 150 nM paclitaxel, and image acquisition began immediately afterwards. Images were taken every five minutes, with one Z-plane image over 48 hours using a 20x objective (NA 0.8). The video is shown from 8 h to 24 h, processing was carried out using FIJI. In the initial field, 100 cells were selected and each was tracked over time. At the start of the time-lapse, it can be seen how the microtubule cytoskeleton changes due to the effect of paclitaxel. Cells entering mitosis remain blocked in mitosis for a time, and those that manage to evade the mitotic arrest complex give rise to multinucleated cells with many small micronuclei. In the case of the U-2 OS line, most of the cells undergoing mitotic slippage subsequently remain non-proliferating until the end of the experiment.

#### Movie 2

Magnified view of a region from movie 1 to show the more real size at which time lapse frames are scored and analyzed for the data.

#### **Movie 3**

Control mitosis. Time-lapse microscopy video of the A549 cell line labelled with histone H2B-mCherry and α-tubulin-eGFP. The top left panel shows histone H2B, whilst the right panel shows the α-tubulin labelling. The lower left panel shows the brightfield view and the right panel shows the composite of the two upper panels. The cells were treated with DMSO and image acquisition began immediately afterwards. Images were taken every 5 seconds with two Z-stacks using a 63x objective (NA 1.40). Processing was carried out using FIJI. At the start of the video, the cell has already separated the centrosomes and the chromatin is beginning to condense. At approximately the 11-minute mark, the nuclear envelope breaks down and the spindle microtubules begin to attach to the kinetochores of the chromosomes. At the 37-minute mark, the cell has become completely rounded and is in metaphase with the chromosomes aligned in two rows. At the 56-minute mark, anaphase begins until karyokinesis and cytokinesis are finally completed, resulting in two genetically identical daughter cells.

#### **Movie 4**

Micronucleus collapse (Fig 3B). Time-lapse microscopy video of the U-2 OS cell line labelled with histone H2B-mCherry and 3xNLS-eGFP. The left panel shows histone H2B, the central panel shows the 3xNLS signal, and the right panel shows the composite image. The cells were treated with 150 nM paclitaxel, and image acquisition began 10 hours after the drug was added. Images were taken every 45 seconds with one Z-plane using a 63x objective (NA 1.40). Processing was carried out using FIJI. Starting with a cell that has evaded the spindle checkpoint and has given rise to a cell with multiple micronuclei, the time-lapse shows how the micronuclei collapse and, in one case, how they can reconstitute themselves.

### <u>Movie 5</u>

Time-lapse microscopy video of the A549 cell line with histone H2B-mCherry and α-tubulin-eGFP labelling. The top panel shows α-tubulin and the bottom panel shows the composite image with histone H2B. The paclitaxel experiments in this work were carried out at 150 nM (central panel). This concentration is sufficient to observe the mitotic phenotype, as the same effect is observed at 7.5 nM (20 times lower – left panel) and at 15 µM (100 times higher – right panel). The differences observed between cell lines are not due to intracellular concentration issues, but rather to the biological characteristics of each species. Images were captured every 30 seconds with 8 Z-stacks using a 63x objective (NA 1.40). Processing was carried out using FIJI with the maximum projection method. 1.5 hours after the start of image acquisition, the cells treated with 7.5 nM and 150 nM enter mitosis, whilst the cell treated with 15 µM does so approximately half an hour later. In all three cases, prior to the breakdown of the nuclear envelope, a ring of poles is observed around the nucleus and another ring at the periphery. As the video progresses, these poles fuse with one another, reducing in number. Finally, all the cells evade the spindle checkpoint and have remained blocked in c-mitosis for approximately 5.5, 7 and 6.5 hours respectively, resulting in micronucleated cells.

**Supplementary Figure 1. Indirect immunofluorescence images of A549 cells in interphase**.

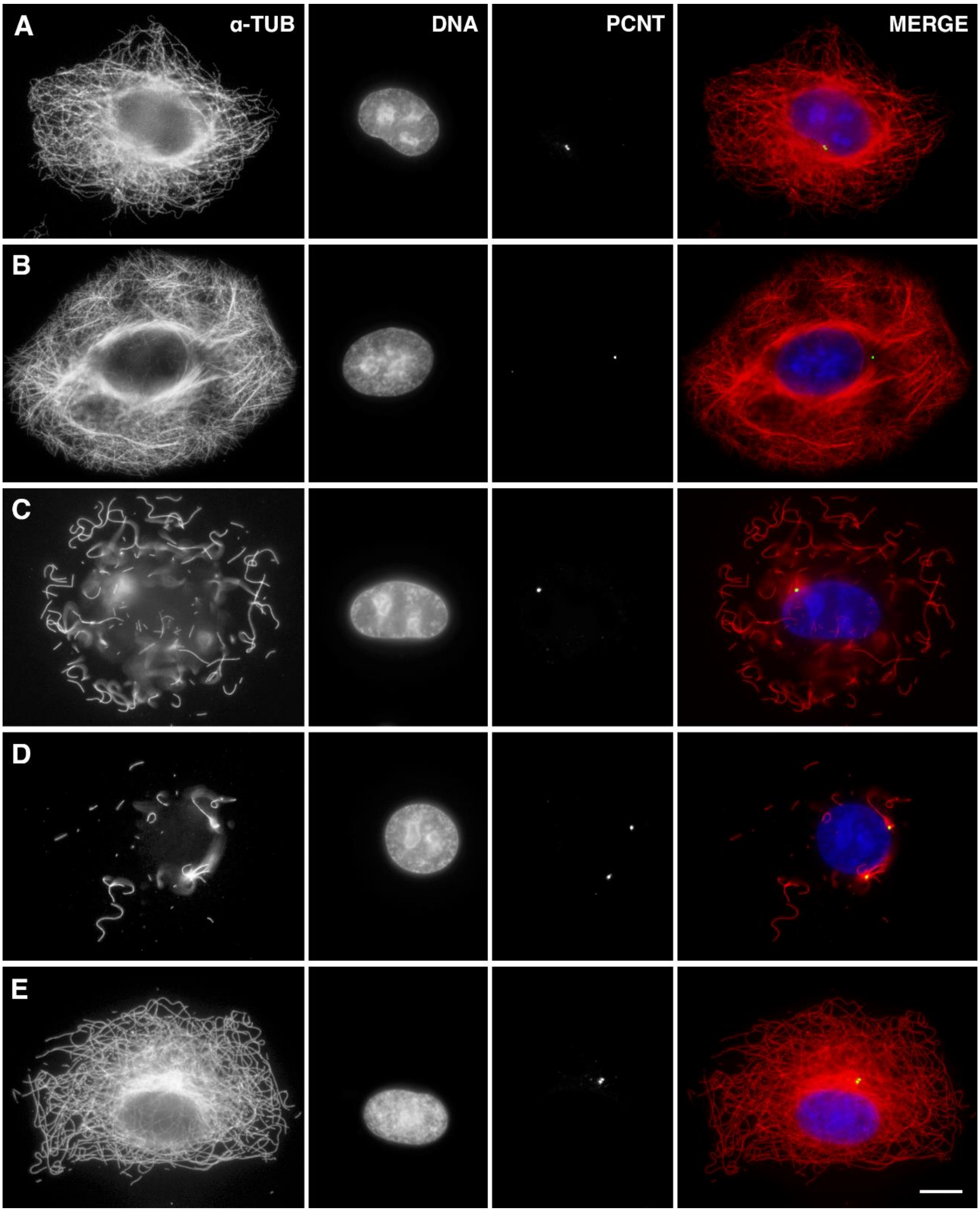

**Supplementary Figure 1. Indirect immunofluorescence images of A549 cells in interphase**. Panels A–E show, from left to right, the immunolocalization of α-tubulin (α-TUB); the cell nuclei (DNA) and the pericentrin (PCNT) signal. The last panel in each row presents the merge of the previous ones. From top to bottom, the rows correspond to the following treatments during 24 hours: (A) Control (DMSO), (B) 150 nM paclitaxel, (C) 5 nM maytansine, (D) 25 nM maytansine and (E) 50 nM GSK923295. Panels A and E show a loose microtubule network; B shows a microtubule network with an excess of microtubules, appearing rigid and with thick bundles, compared to A and E. Panels C and D show varying degrees of depolymerization of the interphase microtubule network, although the region where the centrosome is located is still visible. As in the other microphotographs shown in this paper, the images were taken in z-planes that were slightly offset from one another in order to optimize the focus on each marker. All images were acquired at the same magnification (100x, NA 1.46). Scale bar: 10 μm.

**Supplementary Figure 2. Indirect immunofluorescence images of A549 cells in interphase**.

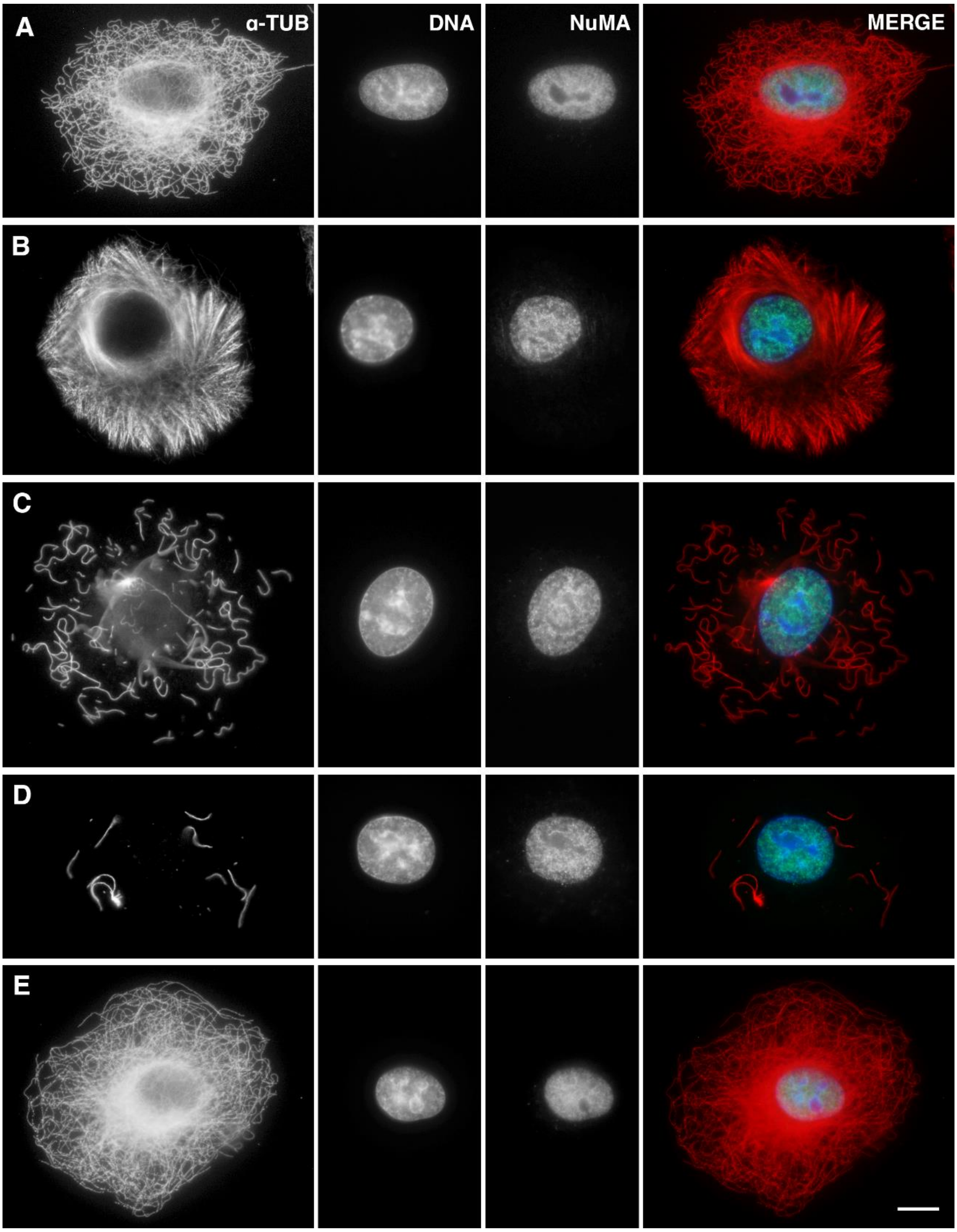

**Supplementary Figure 2. Indirect immunofluorescence images of A549 cells in interphase**. Panels A–E show, from left to right, the immunolocalization of α-tubulin (α-TUB); the cell nuclei (DNA) and the immunolocalization of NuMA (NuMA). The last panel in each row presents the merge of the previous ones. From top to bottom, the rows correspond to the following treatments: (A) Control (DMSO), (B) 150 nM paclitaxel, (C) 5 nM maytansine, (D) 25 nM maytansine and (E) 50 nM GSK923295. Panels A and E show a loose microtubule network in which the organization of the cytoskeleton is indistinguishable between A (control) and E (CENP-E inhibition). Panel B shows a microtubule network with an excess of microtubules and thick bundles, appearing rigid, with fewer curves than the control; C and D show varying degrees of depolymerization of the interphase microtubule network, although the region where the centrosome(s) is/are located is still visible. In the DAPI-stained panels, the A-T- rich heterochromatic regions are visible, and in the channel overlay in the last column, it can be seen that DAPI staining differs from NuMA immunolocalization. All images were acquired at the same magnification (100x, NA 1.46). Scale bar: 10 µm.

**Supplementary Figure 3. Indirect immunofluorescence images of A549 cells in mitosis**.

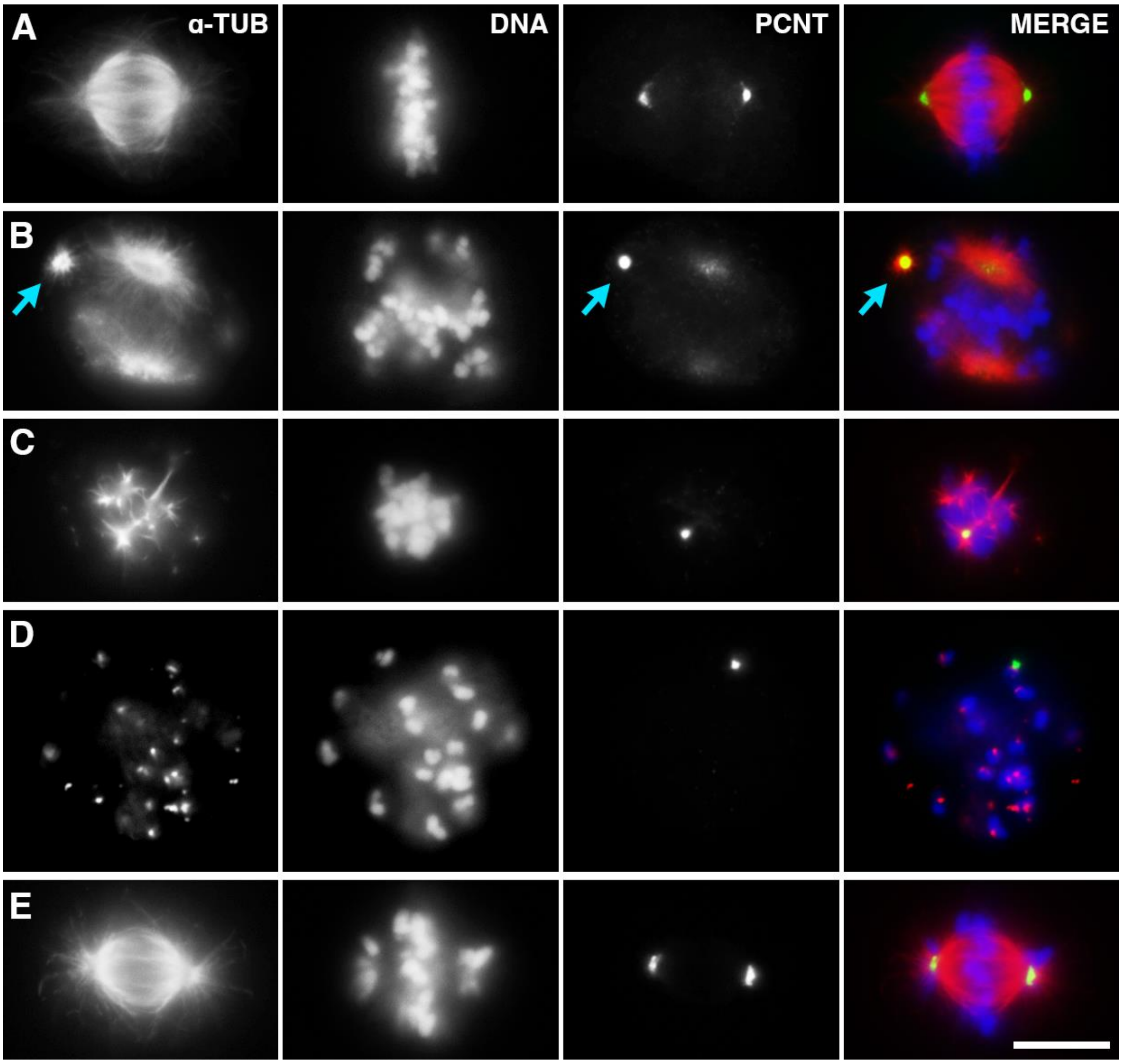

**Supplementary Figure 3. Indirect immunofluorescence images of A549 cells in mitosis**. Panels A–E show, from left to right, the immunolocalization of α-tubulin (α-TUB); mitotic chromosomes stained with DAPI (DNA) and the pericentrin (PCNT) signal. The last panel in each row presents the merge of the previous ones. From top to bottom, the rows correspond to the following treatments: (A) Control (DMSO), (B) 150 nM paclitaxel, (C) 5 nM maytansine, (D) 25 nM maytansine and (E) 50 nM GSK923295. Panels A and E show a control bipolar spindle, but whilst A shows all chromosomes at the equatorial plate, E shows, in addition to a pseudo-equatorial plate, some chromosomes near the cell poles, visualized by their PCNT labelling in A and E. Panels B and C show multiple non-functional poles (blue arrows), large in B (paclitaxel, stabilizer) and small in C (5 nM maytansine, destabilizer); with a higher concentration of maytansine (25 nM) in D, the poles disappear completely and tubulin appears as discrete dots that usually coincide with the centromeric regions of the chromosomes. In both B and D, the chromosomes are seen scattered throughout the cytoplasm; occasionally (C) they cluster in the center of the cell. PCNT, with agents that affect tubulin (B, C and D), appears delocalized relative to the tubulin poles. All images were acquired at the same magnification (100x, NA1.46). Scale bar: 10 µm.

**Supplementary Figure 4. Indirect immunofluorescence images of A549 cells in mitosis.**

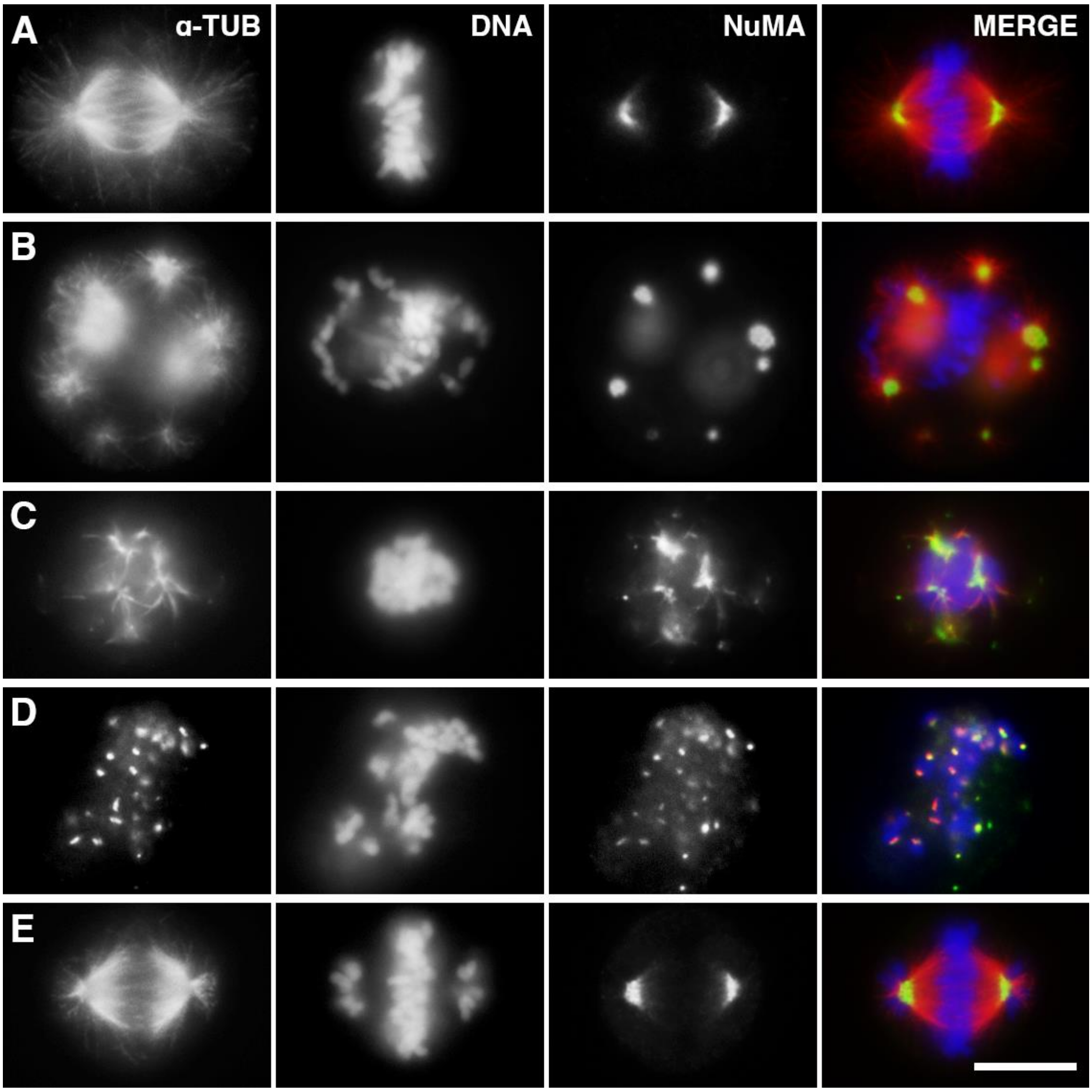

**Supplementary Figure 4. Indirect immunofluorescence images of A549 cells in mitosis.** Panels A–E show, from left to right, the immunolocalization of α-tubulin (α-TUB); mitotic chromosomes stained with DAPI (DNA) and the immunolocalization of NuMA (NuMA). The last panel in each row presents the merge of the previous ones. From top to bottom, the rows correspond to the following treatments: (A) Control (DMSO), (B) 150 nM paclitaxel, (C) 5 nM maytansine, (D) 25 nM maytansine and (E) 50 nM GSK923295. As in Figure 3, A and E show a normal bipolar mitotic spindle in both cases. B shows multiple poles of varying sizes in the presence of paclitaxel (six in focus, two out of focus); C shows small star-shaped poles and D small discrete foci of tubulin, which, in general, coincide with the chromosomal centromeres. Panel A shows the chromosomes at the equatorial plate; B, C and D show hypercondensed chromosomes, dispersed in the cytoplasm (B and D) or clustered in the central region (C); and E’ shows the chromosomes at the pseudo-equatorial plate except for two groups near each pole of the bipolar spindle. Panels A and E show NuMA localized at the poles of the spindle; B and C show NuMA localized at all tubulin-free poles, and in D generally coinciding with the discrete tubulin spots. All images were acquired at the same magnification (100x, NA 1.46). Scale bar: 10 µm.

**Supplementary Figure 5. Indirect immunofluorescence images of interphase A549 cells following SAC evasion.**

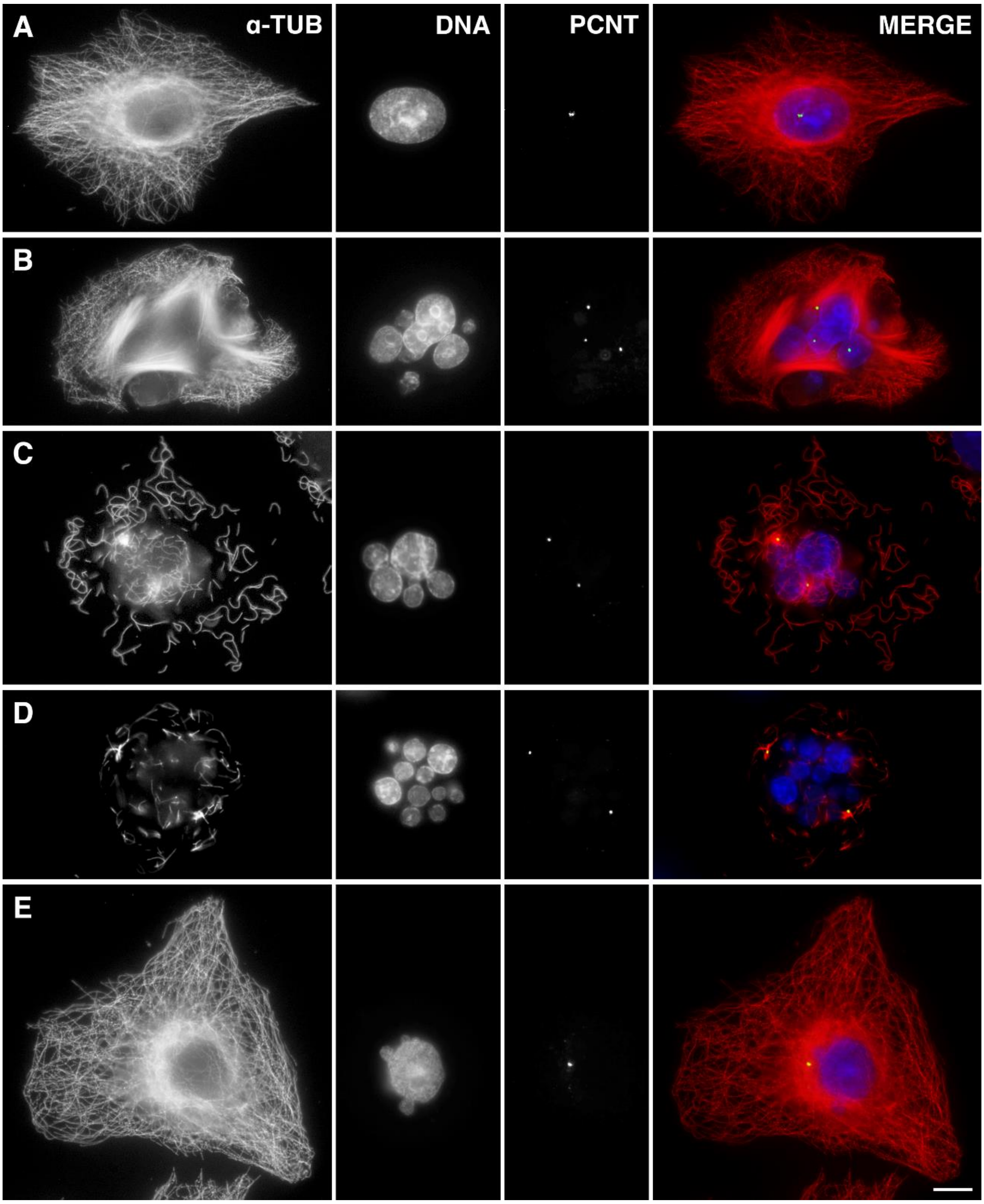

**Supplementary Figure 5. Indirect immunofluorescence images of interphase A549 cells following SAC evasion.** Panels A–E show, from left to right, the immunolocalization of α-tubulin (α-TUB); the cell nuclei stained with DAPI (DNA) and the pericentrin (PCNT) signal. The last panel in each row presents the merge of the previous ones. From top to bottom, the rows correspond to the following treatments: (A) Control (DMSO), (B) 150 nM paclitaxel, (C) 5 nM maytansine, (D) 25 nM maytansine and (E) 50 nM GSK923295. In A and E, we observe a loose cytoskeleton with a control-like appearance; however, whilst in A we see a normal nucleus, in E (GSK) we see a restitution nucleus with evaginations that may correspond to micronuclei that have remained attached to the main nucleus via the nuclear envelope. In B (paclitaxel), we observe an abundant, rigid cytoskeleton with thick microtubule bundles and the presence of numerous micronuclei corresponding to three centrosomes. In C and D, with maytansine, we see varying degrees of cytoskeletal disorganization, becoming increasingly absent, numerous micronuclei; and in C and D, in both cases, two centrosomes per cell. All images were acquired at the same magnification (100x, NA 1.46). Scale bar: 10 μm.

**Supplementary Figure 6. Indirect immunofluorescence images of interphase A549 cells following SAC evasion.**

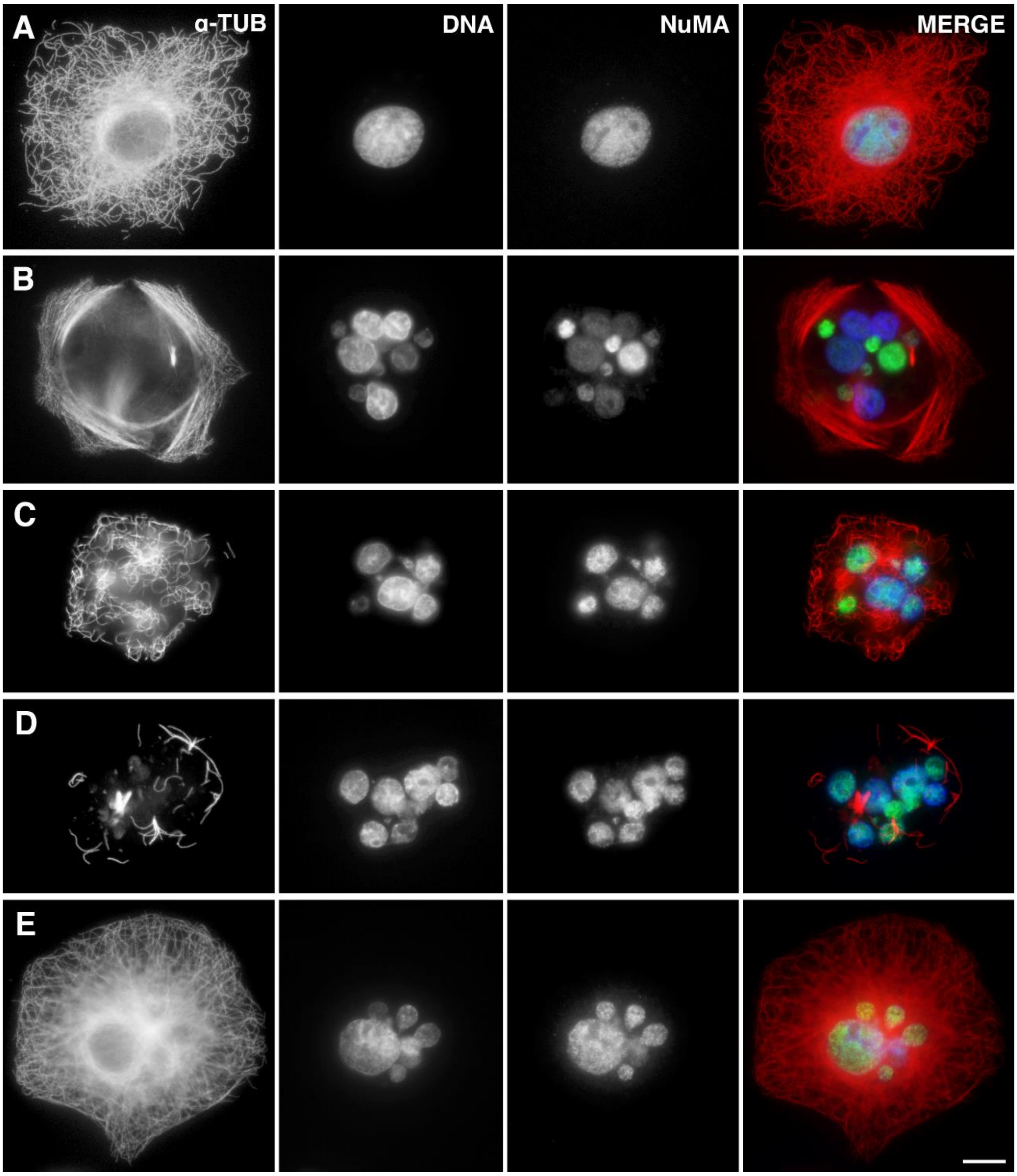

**Supplementary Figure 6. Indirect immunofluorescence images of interphase A549 cells following SAC evasion.** Panels A–E show, from left to right, the immunolocalization of α-tubulin (α-TUB); the cell nuclei stained with DAPI (DNA) and the immunolocalization of NuMA (NuMA). The last panel in each row presents the merge of the previous ones. From top to bottom, the rows correspond to the following treatments: (A) Control (DMSO), (B) 150 nM paclitaxel, (C) 5 nM maytansine, (D) 25 nM maytansine and (E) 50 nM GSK923295. Panels A and E show normal, loose cytoskeletons; A shows a normal nucleus, whilst E’ and E’’ show micronuclei. In B, a typical cytoskeleton is observed following treatment with stabilizing drugs, with rigid, abundant microtubules and thick microtubule bundles, in contrast two cytoskeletons with sparse microtubules in C and D, following treatment with the destabilizing agent maytansine. Panels B, C and D show micronuclei in cells that have evaded the spindle checkpoint and show NuMA with a heterogeneous signal among these micronuclei. All images were acquired at the same magnification (100x, NA 1.46). Scale bar: 10 µm.

**Supplementary Figure 7. Frames from live-cell time-lapse microscopy experiments**.

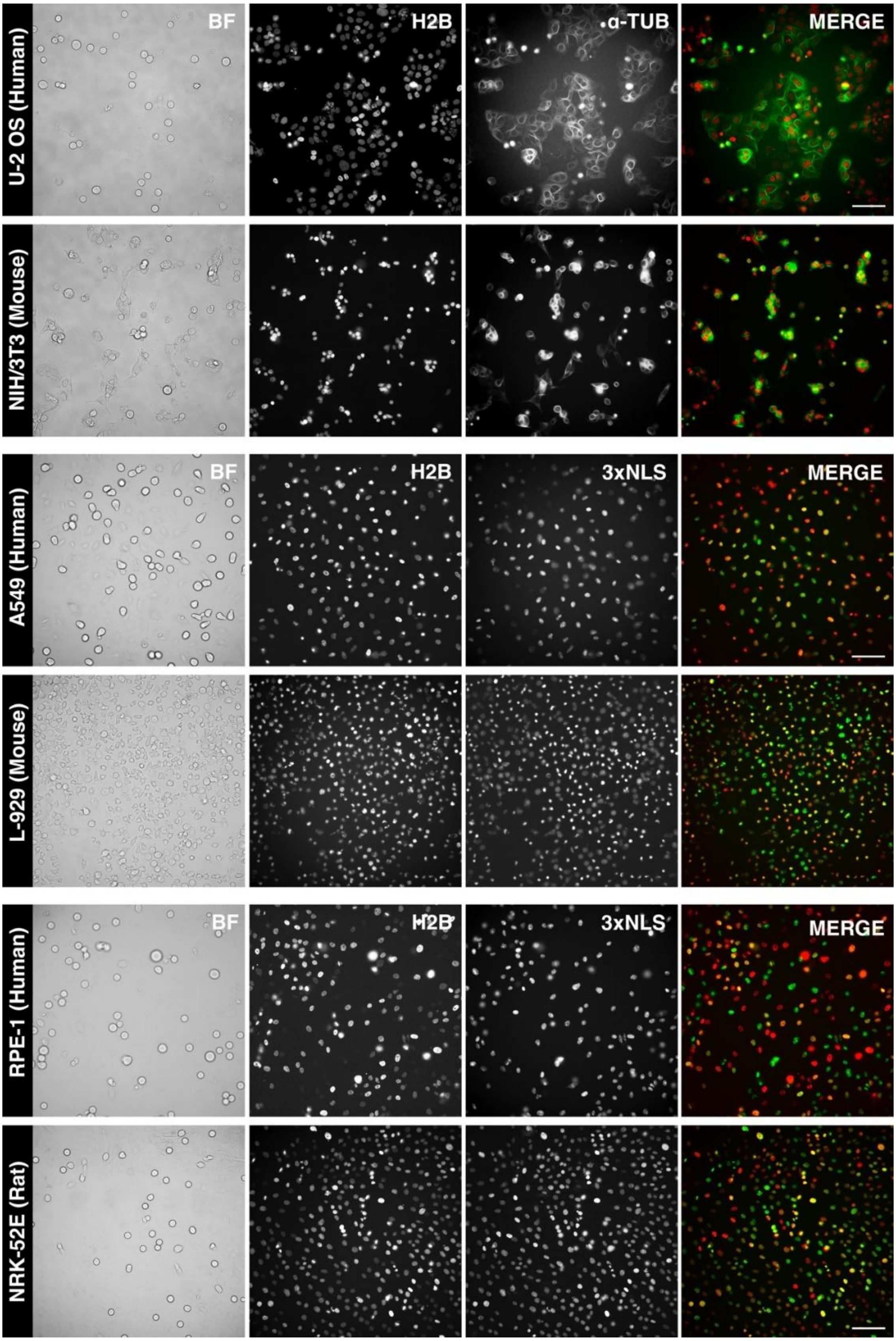

**Supplementary Figure 7. Frames from live-cell time-lapse microscopy experiments**. Each panel shows a human cell line (top) and a rodent cell line (bottom). In the top panel, the cells were treated with 150 nM paclitaxel and show labelling with histone H2B-mCherry and α-tubulin-eGFP. In the central panel, A549 is labelled with H2B-mCherry and 3xNLS-eGFP, and L-929 with H2B-eGFP and 3xNLS-mCherry; both were treated with 25 nM of maytansine. In the bottom panel, RPE-1 is labelled with H2B-mCherry and 3xNLS-eGFP, and NRK-52E is labelled with H2B-eGFP and 3xNLS-mCherry, treated with 50 nM and 1 µM of GSK923295, respectively. Image acquisition for the multi-well experiments was performed by taking images every 5 minutes for 48 hours using a 20x objective. For data collection and subsequent analysis, a total of 100 cells per replicate were manually counted in each case, with time-lapse tracking performed on each individual cell. The frames in the figure show representative examples of the different experiments carried out after 12 hours of treatment. Movies 1 and 2 show the complete time-lapse of the U-2 OS and NRK-52E cell lines shown in this figure. Scale bar: 100 µm.

**Supplementary Figure 8. The proliferating fraction of human and rodents cell lines is species-independent.**

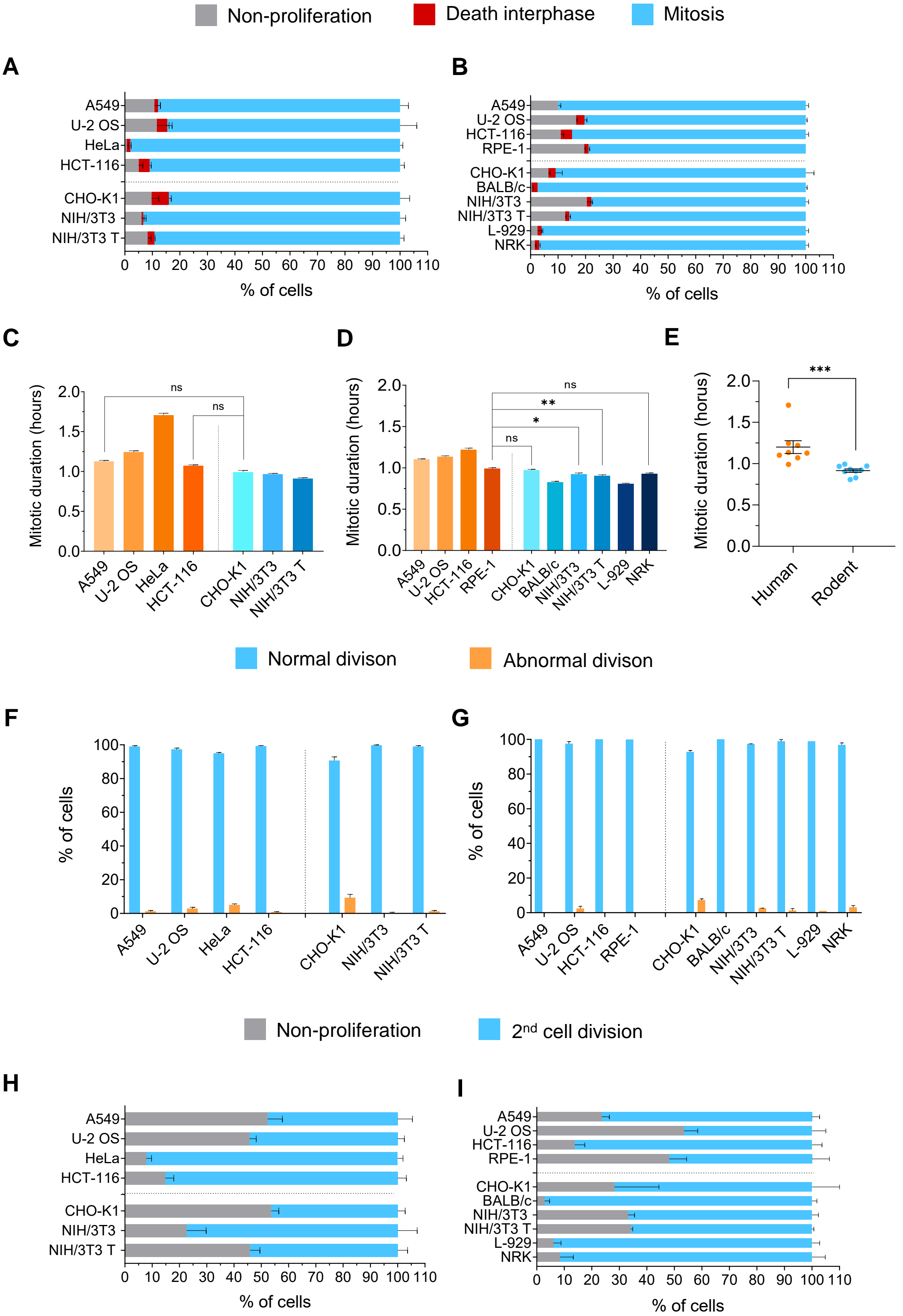

**Supplementary Figure 8. The proliferating fraction of human and rodents cell lines is species-independent.** Comparison between human and rodent cell lines under control treatment (DMSO) for 48-hours by live-cell microscopy. **(A-B)** Cell states. **(C-E)** Duration of mitosis under control conditions. (C, D) Quantification of mitotic duration (in hours) across human and rodent cell lines. In each graph: human cell lines (left-warm colors) and rodent cell lines (right-cool colors). Statistical significance was determined using Kruskal-Wallis test followed by Dunn’s post-hoc test. The comparison between each human line and each rodent line is statistically significant ($p < 0.0001$). The graphs show the exceptions in the p-values. (E) Comparison of mean mitotic duration between human and rodent taxonomic groups. Each dot represents the mean value of an individual cell line. Statistical significance was determined using Mann-Whitney test. ($*p < 0.05$; $**p < 0.01$; $***p < 0.001$, $****p < 0.0001$). **(F-G)** Type of division. **(H-I)** Fate of daughter cells upon exit from mitosis. (A, C, F and H) Cell lines expressing H2B and α-tubulin markers. (B, D, G and I) Cell lines expressing H2B and NLS markers. (D, E, H and I) Human cell lines (top) and rodent cell lines (bottom). “Mitosis” indicates that the cells entered division during the course of the experiment. Figures H and I indicate that daughter cells enter division once again.

**Supplementary Figure 9. Average duration (hours) of arrest in c-mitosis**.

**A**

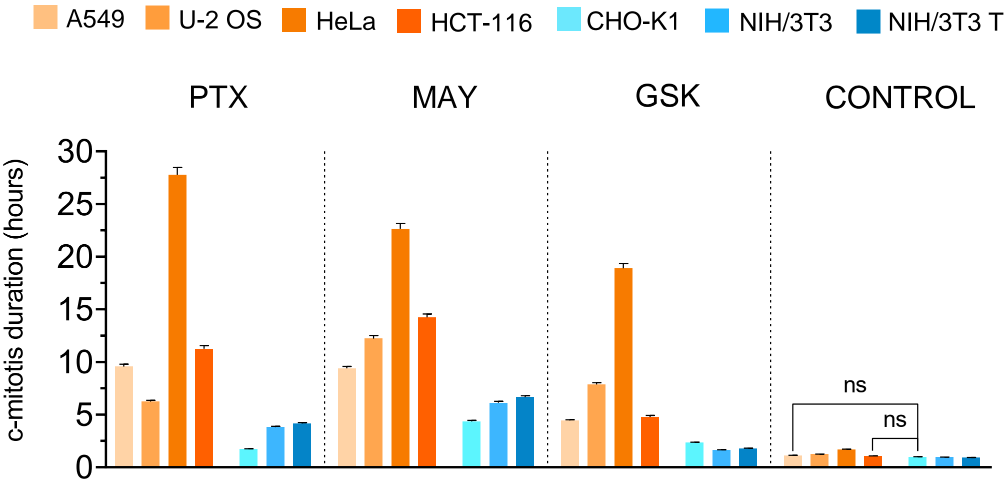


**B**

| | A549 | U-2 OS | HeLa | HCT-116 | CHO-K1 | NIH/3T3 | NIH/3T3 T |
|---|---|---|---|---|---|---|---|
| Paclitaxel | 9.57 ± 0.21 | 6.24 ± 0.12 | 27.79 ± 0.68 | 11.27 ± 0.30 | 1.74 ± 0.02 | 3.82 ± 0.07 | 4.16 ± 0.09 |
| Maytansine | 9.40 ± 0.17 | 12.23 ± 0.29 | 22.65 ± 0.52 | 14.23 ± 0.32 | 4.37 ± 0.09 | 6.14 ± 0.13 | 6.66 ± 0.14 |
| GSK923295 | 4.44 ± 0.08 | 7.86 ± 0.17 | 18.89 ± 0.47 | 4.78 ± 0.14 | 2.36 ± 0.03 | 1.65 ± 0.03 | 1.79 ± 0.03 |
| Control | 1.13 ± 0.01 | 1.24 ± 0.01 | 1.70 ± 0.02 | 1.07 ± 0.01 | 0.99 ± 0.02 | 0.97 ± 0.00 | 0.91 ± 0.01 |

**C**

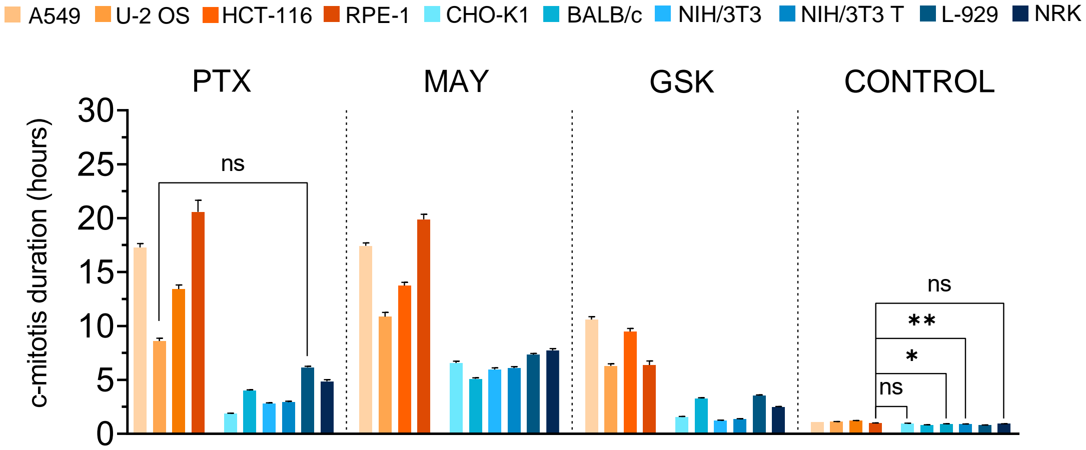


**D**

| | A549 | U-2 OS | HCT-116 | RPE-1 | CHO-K1 | BALB/c | NIH/3T3 | NIH/3T3 T | L-929 | NRK |
|---|---|---|---|---|---|---|---|---|---|---|
| Paclitaxel | 17.30 ± 0.35 | 8.61 ± 0.26 | 13.43 ± 0.37 | 20.59 ± 1.07 | 1.89 ± 0.03 | 4.00 ± 0.08 | 2.79 ± 0.07 | 2.94 ± 0.08 | 6.17 ± 0.09 | 4.88 ± 0.15 |
| Maytansine | 17.45 ± 0.26 | 10.87 ± 0.38 | 13.75 ± 0.30 | 19.89 ± 0.46 | 6.57 ± 0.15 | 5.09 ± 0.10 | 5.97 ± 0.15 | 6.09 ± 0.13 | 7.35 ± 0.10 | 7.73 ± 0.17 |
| GSK923295 | 10.60 ± 0.27 | 6.30 ± 0.19 | 9.48 ± 0.28 | 6.37 ± 0.39 | 1.56 ± 0.05 | 3.29 ± 0.06 | 1.25 ± 0.02 | 1.37 ± 0.03 | 3.54 ± 0.08 | 2.48 ± 0.05 |
| Control | 1.10 ± 0.00 | 1.14 ± 0.01 | 1.22 ± 0.17 | 0.99 ± 0.01 | 0.97 ± 0.01 | 0.83 ± 0.01 | 0.92 ± 0.01 | 0.90 ± 0.01 | 0.80 ± 0.00 | 0.93 ± 0.00 |

**Supplementary Figure 9. Average duration (hours) of arrest in c-mitosis**. Treatment with paclitaxel (150 nM), maytansine (25 nM) and GSK923295 (50 nM in human cells, 250 nM in CHO-K1, 1 µM in BALB/c, NIH/3T3, NIH/3T3 T, L-929 and NRK). **(A-B)** Cell lines expressing H2B and α-tubulin markers and **(C-D)** cell lines expressing H2B and NLS markers. In each graph: human cell lines (left-warm colors) and rodent cell lines (right-cool colors). Statistical significance was determined using Kruskal-Wallis test followed by Dunn’s post-hoc test. The comparison between each human line and each rodent line is statistically significant ($p < 0.0001$). The graphs show the exceptions in the p-values (*$p < 0.05$; **$p < 0.01$; ***$p < 0.001$, ****$p < 0.0001$). In all cases, regardless of cell line type and treatment, rodent cell lines evade the spindle checkpoint—that is, they exit mitosis—much faster than human cell lines.

**Supplementary Figure 10. Antimitotic drug treatment extends cell cycle duration and induces accelerated post-slippage cell death in human compared to rodent cell lines.**

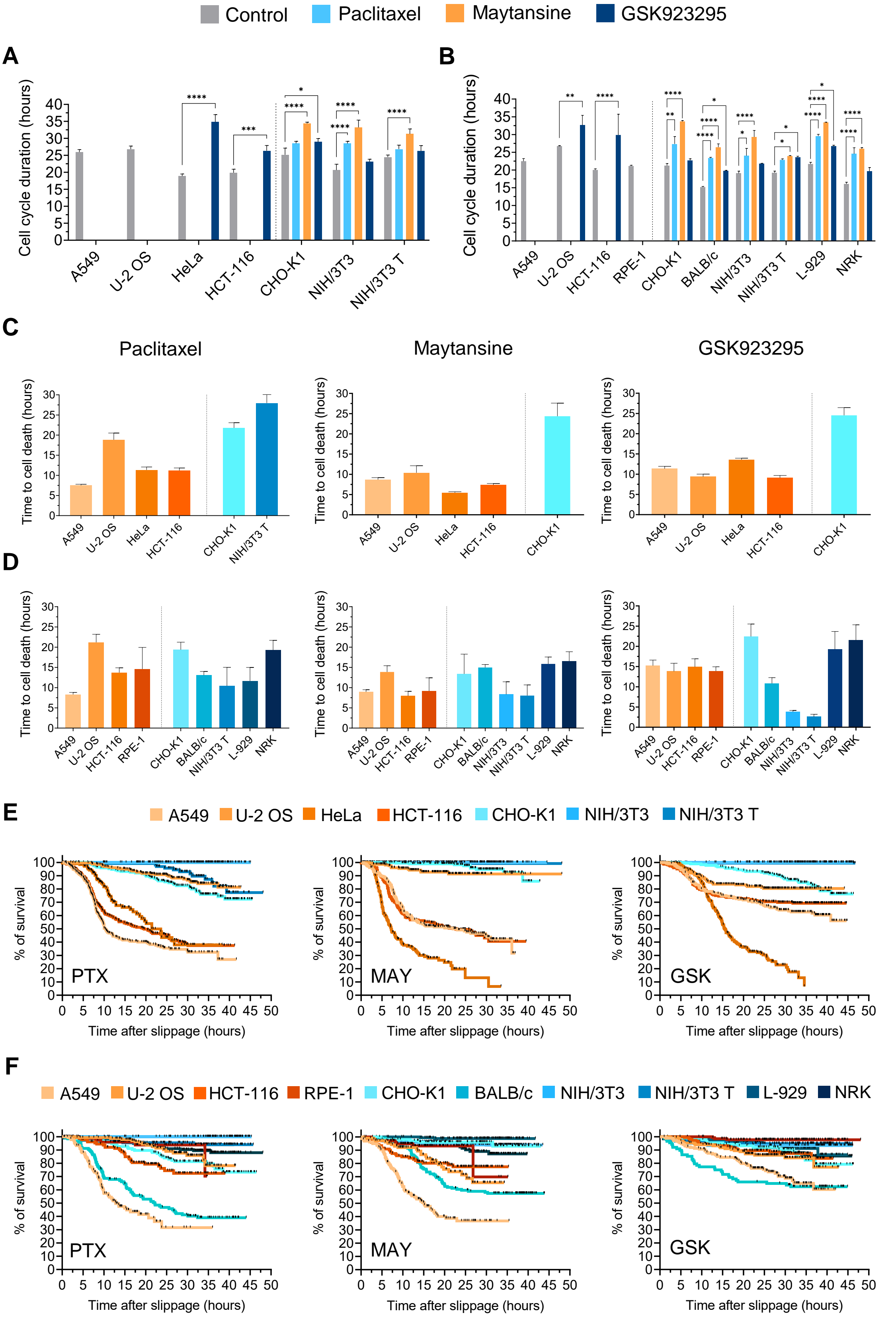

**Supplementary Figure 10. Antimitotic drug treatment extends cell cycle duration and induces accelerated post-slippage cell death in human compared to rodent cell lines.** Treatment with paclitaxel (150 nM), maytansine (25 nM) and GSK923295 (50 nM in human cells, 250 nM in CHO-K1, 1 µM in BALB/c, NIH/3T3, NIH/3T3 T, L-929 and NRK). **(A-B)** Quantification of overall cell cycle length (in hours) across human and rodent cell lines. (A) H2B and α-tubulin markers and (B) H2B and NLS markers. In each graph: human lines (left) and rodent lines (right). The rodent cell lines survive the treatments and manage to complete a new cycle, but this cycle is longer than that of the control cycle. Statistical significance was determined using two-way ANOVA followed by Dunnett’s post-hoc test. ($*p < 0.05$; $**p < 0.01$; $***p < 0.001$, $****p < 0.0001$). **(C-D)** Time to cell death following mitotic slippage. (C) Cell lines expressing H2B and α-tubulin markers and (D) H2B and NLS markers. In each graph: human lines (left-warm colors) and rodent lines (right-cool colors). Human cell lines generally exhibit a shorter latency period until cell death following exposure to all compounds, but the time to death among the subset of cells that died revealed no consistent lineage-specific differences. **(E-F)** Kaplan-Meier survival curves depicting the percentage of cell survival over time (hours post-slippage) for individual human (warm colors) and rodent (cool blue colors) cell lines. (E) Cell lines expressing H2B and α-tubulin markers and (F) cell lines expressing H2B and NLS markers. Individual monitoring of cell lines reveals that, generally, human cell lines exhibit rapid cell death following slippage, whilst rodent cell lines maintain significantly higher survival rates, with a few exceptions such as the BALB/c mouse line.

**Supplementary Figure 11. Basic cytogenetic analysis of the cell lines used.**

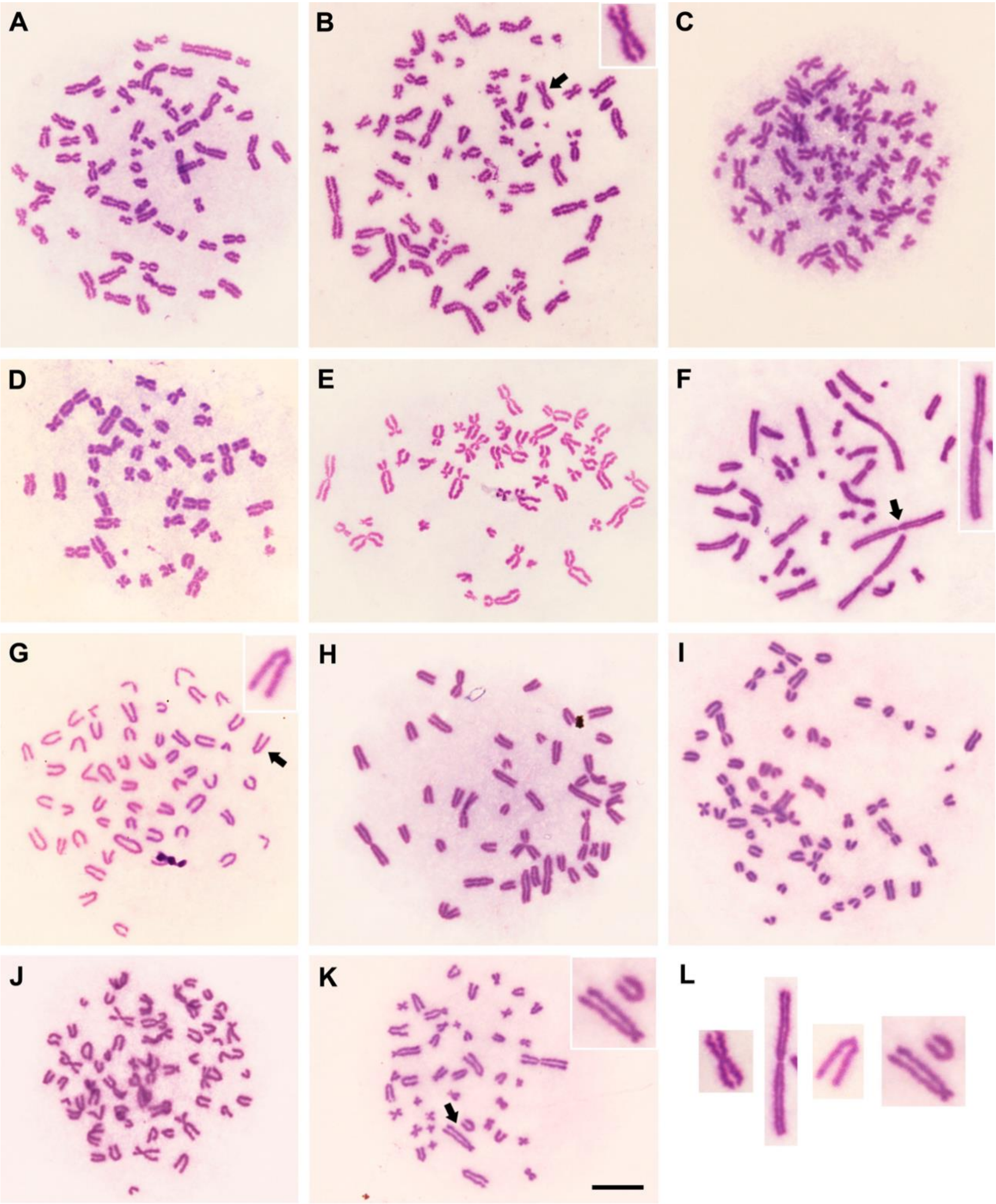

**Supplementary Figure 11. Basic cytogenetic analysis of the cell lines used.** **(A)** A549, **(B)** U-2 OS, **(C)** HeLa, **(D)** HCT-116, **(E)** hTERT RPE-1, **(F)** CHO-K1, **(G)** BALB/c SV40, **(H)** NIH/3T3, **(I)** NIH/3T3 T, **(J)** L-929 and **(K)** NRK-52E. **(L)** From left to right: human, Chinese hamster, mouse and rat chromosomes. The cells were treated with 0.5 µM nocodazole for 16 hours. Subsequently, following hypotonic treatment, they were fixed with Carnoy’s solution and stained with Giemsa to verify the karyotype of the cell lines. **(A–E)** Human cell lines; all show a predominance of meta- or submetacentric chromosomes. **(F–K**) Rodent cell lines. Panel F shows the typical long, thin chromosomes of the chinese hamster; panels G–J show mouse cell lines in which acrocentric chromosomes predominate; and panel K shows rat chromosomes which, although not very different from human chromosomes morphologically, contain a considerable number of acrocentric chromosomes—some of which are large—that are characteristic of this species. Scale bar: 10 µm.
